# Exploring sugar signaling dynamics in industrial yeast strains with enhanced xylose metabolism

**DOI:** 10.64898/2026.12.19.775447

**Authors:** Gisele Cristina de Lima Palermo, Viktor C. Persson, Marie F. Gorwa-Grauslund, Leandro Vieira dos Santos

**Affiliations:** University of Campinas (UNICAMP), Genetics and Molecular Biology Graduate Program, Institute of Biology, Campinas, São Paulo 13083-862, Brazil; Division of Biotechnology and Applied Microbiology, Department of Process and Life Science Engineering, Lund University, P.O. Box 124, SE-221 00 Lund, Sweden; Novonesis, Gammel Venlighedsvej 14, DK-2970 Hørsholm, Denmark; Manchester Institute of Biotechnology, University of Manchester, 131 Princess Street, Manchester M1 7DN, UK

**Keywords:** *Saccharomyces cerevisiae*, industrial strains, xylose, biosensors, sugar sensing

## Abstract

Lignocellulosic biomass is a promising renewable feedstock for biochemical production, but its hemicellulose fraction contains substantial levels of xylose which *Saccharomyces cerevisiae* does not naturally ferment. Although genetically engineered strains capable of xylose consumption have been developed, the utilization of xylose remains inefficient compared to glucose. A complex regulatory network dictates the phenotypical responses of the cell through the sensing of extracellular and intracellular sugars. Sensing of xylose may be a key bottleneck, as the yeast’s sugar signaling pathways primarily respond to glucose and do not sense the pentose as a fermentable carbon sugar. Here, we investigated whether mutations that enhance xylose consumption impact sugar signaling by employing fluorescent biosensors to monitor the *in vivo* sugar signalome of xylose-consuming strains derived from the industrial PE-2 strain. Biosensor validation in industrial strains with different xylose assimilation pathways confirmed functional glucose signaling in the PE-2 background. However, while xylose isomerase-based strains demonstrated the previously reported xylose-induced activation of the *SUC2p* and *TPS1p* biosensors, strains utilizing xylose reductase/xylitol dehydrogenase displayed a distinct signaling profile, indicating that sugar signaling responses are not readily conserved across xylose-consuming strains. Among the beneficial mutants analyzed, loss of function mutations at *YFH1* showed significant signaling alterations, particularly decreased *SUC2p* and *TPS1p* induction on non-fermentable sugars, which may correlate with increased xylose catabolism. Real-time monitoring of xylose fermentation by state-of-the-art online flow cytometry and spectrophotometry further linked signaling dynamics to fermentation states. Overall, the findings support the idea that intracellular metabolism, rather than extracellular xylose itself, is a key driver of signaling output and highlights the importance of mutations that enhance its initial metabolism to remodel sugar signaling and promote efficient fermentation.

## Introduction

Lignocellulosic biomass is a promising renewable feedstock for the sustainable production of fuels and biochemicals (Long et al., 2025; Sulis et al., 2025). Derived from abundant agro-industrial residues, such as sugarcane bagasse and straw, this biomass is rich in carbohydrates, primarily glucose and xylose, which can be converted into value-added products through microbial fermentation (Baskar et al., 2024; Francois et al., 2020; Isikgor & Becer, 2015). Among industrial microorganisms, *Saccharomyces cerevisiae* is particularly attractive due to its high fermentative capacity, robustness, and tolerance to industrial stresses (Kwak & Jin, 2017; Parapouli et al., 2020). However, its inability to naturally ferment xylose limits the efficient conversion of lignocellulosic hydrolysates (Hahn-Hägerdal et al., 2007; Zha et al., 2021; Zhang et al., 2025).

Considerable efforts have been devoted to engineering *S. cerevisiae* for efficient xylose fermentation, primarily through the introduction of heterologous xylose reductase/xylitol dehydrogenase (XR/XDH) or xylose isomerase (XI) pathways, coupled with improvements in xylose transport, pentose phosphate pathway flux, and redox balance (Hahn-Hägerdal et al., 2007; Kwak & Jin, 2017; Bueno et al., 2020; Santos et al., 2025). Adaptive laboratory evolution (ALE) has further identified beneficial mutations in genes associated with iron-sulfur cluster biogenesis and metal homeostasis (*ISU1*, *NFS1*, and *PMR1*), the high-osmolarity glycerol (HOG) pathway (*HOG1*, *SSK1*, *SSK2*, and *PBS2*), cAMP/PKA signaling (*IRA2*), and phosphate metabolism (*PHO13*) (Santos et al., 2016; Sato et al., 2016; Verhoeven et al., 2017; Hector et al., 2022; Zhang et al., 2024; Kim et al., 2013). Despite these advances, xylose fermentation generally remains less efficient than glucose fermentation, suggesting that limitations extend beyond the introduced metabolic pathways and may involve broader cellular regulatory responses.

In *S. cerevisiae*, carbon source availability is integrated through interconnected signaling pathways that coordinate nutrient uptake, metabolism, growth, and stress responses. Three major systems contribute to glucose sensing and signaling: Snf3p/Rgt2p, which senses extracellular glucose and regulates hexose transporter expression; SNF1/Mig1p, which controls glucose repression and the utilization of alternative carbon sources; and cAMP/PKA, which integrates extracellular and intracellular metabolic signals to regulate growth and stress responses (Fig. 1) (Conrad et al., 2014; Santangelo, 2006; Brink et al., 2021; Kim et al., 2024; Ballin et al., 2025). However, unlike glucose, xylose often triggers a respiratory or starvation-like transcriptional response rather than a fermentative one, even in engineered *S. cerevisiae* strains, potentially contributing to inefficient xylose fermentation (Jin et al., 2004; Matsushika et al., 2014; Runquist et al., 2009; Salusjärvi et al., 2006; Palermo et al., 2021; Li et al., 2025). To investigate these responses, Brink et al. (2016) developed a set of *in vivo* fluorescent biosensors that enable single-cell monitoring of sugar-responsive transcriptional activity. Subsequent studies demonstrated that xylose induces distinct signaling profiles in strains engineered with XR/XDH or XI pathways (Osiro et al., 2018; Persson et al., 2023), potentially influenced by intracellular metabolic intermediates generated during xylose assimilation (Borgström et al., 2022). Furthermore, deletions of *ISU1* and *IRA2* were shown to alter sugar-responsive transcriptional profiles, suggesting a connection between genetic adaptation and regulatory responses to xylose (Osiro et al., 2019). More recently, SNF3-dependent responses to extracellular xylose have also been reported, indicating that both extracellular sensing and intracellular metabolism may contribute to xylose signaling (Bolzico et al., 2025).

**Figure 1.**
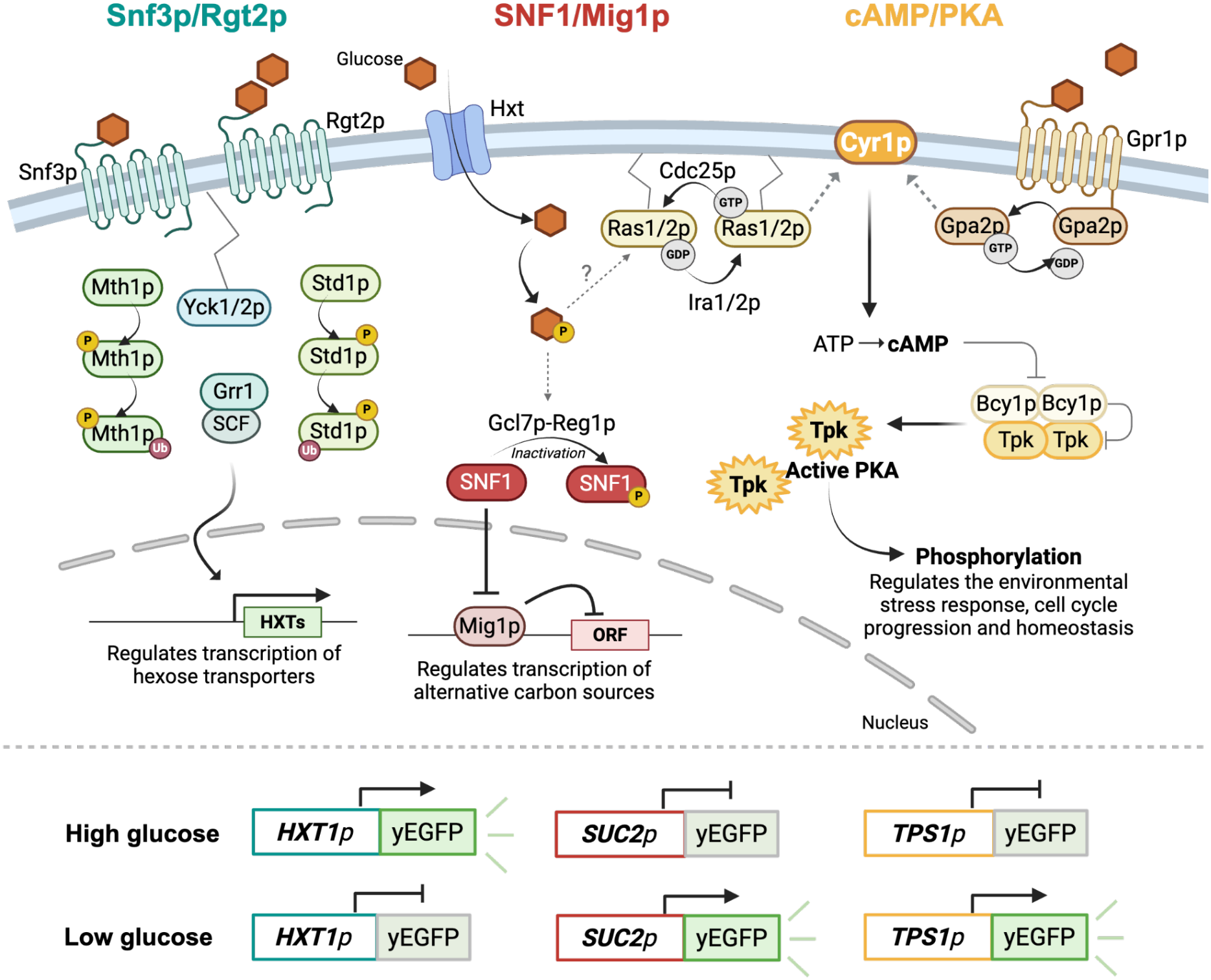
Overview of the main sugar signaling pathways in *S. cerevisiae* and the fluorescent biosensors used in this study. The promoters of *HXT1*, *SUC2*, and *TPS1*, associated with the Snf3p/Rgt2p (green), SNF1/Mig1p (red), and cAMP/PKA (yellow) signaling pathways, respectively, were fused to the yeast-enhanced green fluorescent protein (yEGFP) reporter. The schematic illustrates glucose-dependent transcriptional responses, with arrows and blunt-ended lines indicating promoter induction and repression, respectively.

However, previous biosensor-based studies have predominantly employed laboratory strains, particularly those derived from W303-1A and engineered with the XR/XDH pathway, while XI-based strains have received limited attention. Whether these regulatory responses are conserved in industrial yeast backgrounds remains poorly understood. Industrial strains often display greater robustness and stress tolerance than laboratory strains, making them particularly relevant for evaluating sugar signaling under industrially relevant conditions (Basso et al., 2008; Della-Bianca et al., 2013; Walker & Basso, 2020; Zhang et al., 2025). Among them, PE-2 is widely used in Brazilian ethanol production and has been successfully engineered for xylose fermentation through the XI pathway (Santos et al., 2016). Recent studies have developed improved xylose-fermenting strains derived from the industrial PE-2 background through ALE, identifying beneficial mutations affecting diverse cellular functions, including the G1 cyclin *CLN3*, glucose-6-phosphate dehydrogenase *ZWF1* (Santos et al., 2026), the yeast frataxin homolog *YFH1*, and the NADPH-dependent aldo-keto reductase *YPR1* (unpublished data). Whether these mutations also influence sugar signaling remains unknown.

Here, we established and validated fluorescent sugar signaling biosensors in industrial PE-2-derived strains carrying either XI or XR/XDH pathways. Using this platform, we characterized the effects of selected mutations associated with improved xylose utilization on sugar-responsive transcriptional profiles and monitored their dynamics during fermentation using online flow cytometry and spectrophotometry. This study aimed to clarify how xylose assimilation pathways and adaptive mutations influence sugar signaling in industrial *S. cerevisiae*, providing insights into the relationship between cellular regulation and fermentative performance.

## Results and discussion

### Establishment and validation of a sugar-signaling biosensor platform in the industrial PE-2 yeast background

To characterize sugar signaling in an industrial yeast background, we selected C5 Trial Yeast (C5TY) as the parental strain (Supplementary table S1). Derived from the industrial *S. cerevisiae* PE-2 background, C5TY was previously engineered for xylose utilization and has been used as a platform to investigate the effects of genetic modifications on xylose metabolism (Santos et al., 2026; Palermo et al., 2021). This strain harbors multiple copies of *xylA* from *Orpinomyces*, overexpression of *XKS1*, *TAL1*, *TKL1*, *RPE1*, and *RKI1*, and deletion of *GRE3*. Importantly, C5TY has not undergone adaptive laboratory evolution (ALE), providing a well-defined genetic background for evaluating the effects of specific mutations associated with improved xylose consumption.

A set of fluorescent biosensors containing the promoters of *SUC2*, *TPS1*, and *HXT1*, previously developed by Brink et al. (2016), was integrated into an intergenic genomic region using the CRISPR/Cas9 EasyClone-MarkerFree toolkit (Jessop-Fabre et al., 2016). These promoter-reporter constructs provide transcriptional readouts associated respectively with the SNF1/Mig1p (*SUC2p*), cAMP/PKA (*TPS1p*), and Snf3p/Rgt2p (*HXT1p*) signaling pathways under different sugar conditions (Fig. 1). The YIpGFP control construct was also integrated to assess background fluorescence. These integrations generated the C5TY biosensor series (C5TY_SUC2p, C5TY_TPS1p, C5TY_HXT1p, and C5TY_YIpGFP), whose fluorescence was initially monitored over 24 h in baffled shake flasks under different glucose concentrations (Fig. 2A–D).

**Figure 2.**
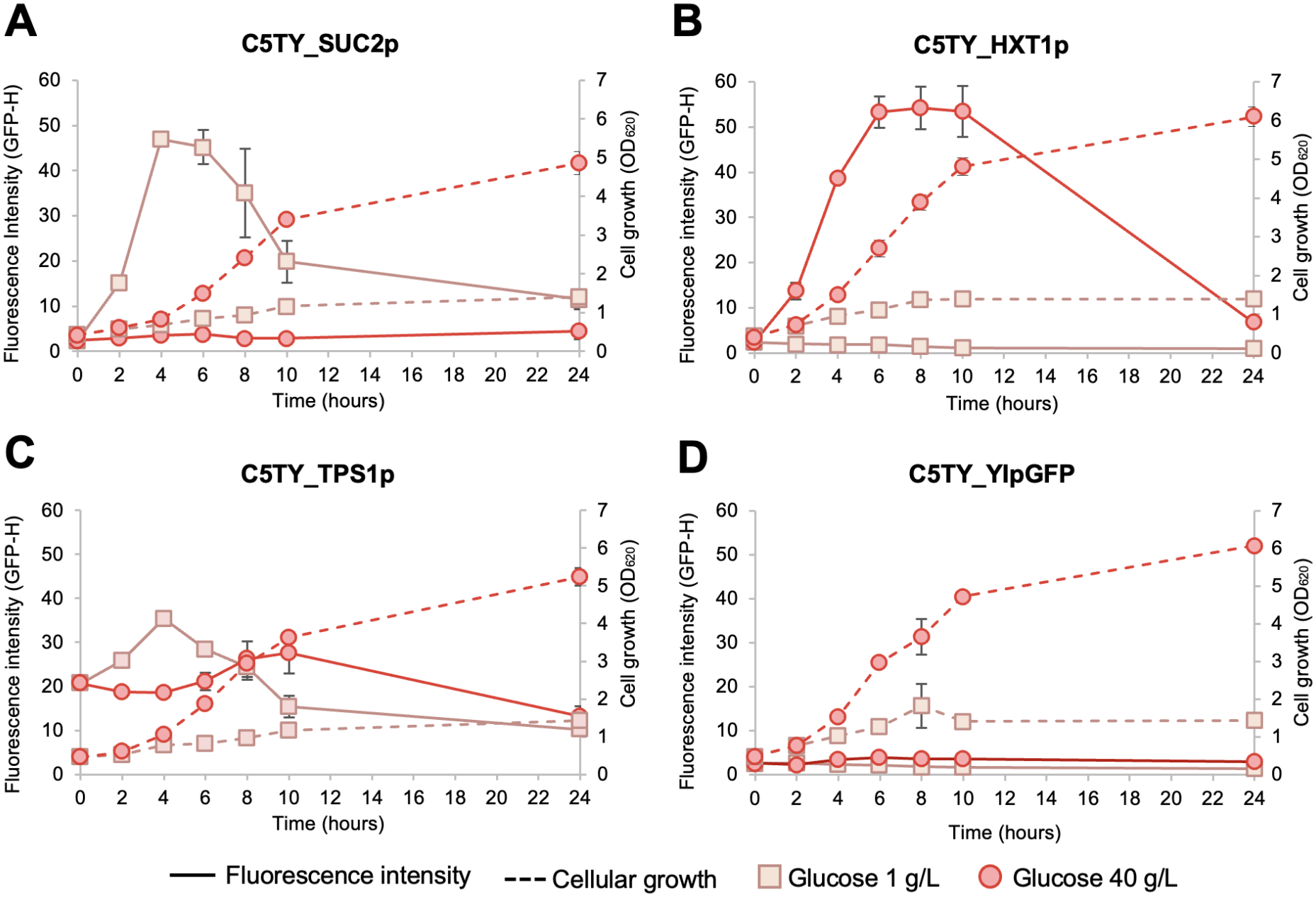
Glucose-responsive fluorescence profiles of sugar-signaling biosensors in the XI-engineered PE-2-derived C5TY strain. Fluorescence intensity (solid lines) represents the geometric mean of GFP-H fluorescence in C5TY strains carrying the *SUC2p* (A), *HXT1p* (B), or *TPS1p* (C) biosensors, or the YIpGFP control (D), cultivated in low (1 g/L) or high (40 g/L) glucose concentrations. Cell growth (dashed lines) is represented by OD_620_ measurements at the corresponding sampling times. Cultivations were performed in two independent biological replicates, and error bars represent standard deviations.

In glucose, the biosensor responses were generally consistent with those previously reported in the laboratory W303 background (Brink et al., 2016; Sup. Fig. S1). *SUC2p* was strongly induced under low-glucose conditions (Fig. 2A), whereas *HXT1p* was predominantly induced at high glucose concentrations (Fig. 2B). *TPS1p* also showed increased fluorescence during the early stages of cultivation under low-glucose conditions, although substantial fluorescence remained detectable at high glucose concentrations (Fig. 2C). Consistent with previous studies (Brink et al., 2016; Osiro et al., 2018, 2019), the *TPS1p* biosensor exhibited basal fluorescence at 0 h, despite cultivation under repressing conditions. The YIpGFP control maintained low fluorescence throughout cultivation, even at high cell densities (Fig. 2D). Together with the comparable growth profiles observed across the biosensor strains, these results confirmed that the reporters retained the expected glucose-responsive behavior in the PE-2-derived background and could therefore be used to investigate responses to xylose.

Following validation in glucose, we examined the biosensor responses to high xylose concentrations. Initial analysis of GFP-H fluorescence distributions revealed apparent population heterogeneity in all strains, including the YIpGFP control (Sup. Fig. S2A). To account for variation associated with cellular scatter properties, GFP-H fluorescence was normalized by cellular size (SSC-A). After normalization, the apparent presence of distinct fluorescence populations largely disappeared in the *HXT1p* and YIpGFP strains, whereas heterogeneous fluorescence distributions remained in the *SUC2p* and, to a lesser extent, *TPS1p* biosensor strains (Sup. Fig. S2B).

In contrast to the faster responses observed in glucose, xylose gradually increased *SUC2p* fluorescence over 24 h, accompanied by a broader fluorescence distribution at later time points (Fig. 3A; Sup. Fig. S3). *TPS1p* displayed a distinct response, with an initial decrease in fluorescence of approximately 51.7% within the first 2 h, followed by a gradual recovery (Fig. 3B; Sup. Fig. S3). In contrast, *HXT1p* remained largely uninduced throughout cultivation (Fig. 3C; Sup. Fig. S3). The fluorescence levels observed in xylose were also substantially lower than those recorded under inducing glucose conditions for both *SUC2p* and *TPS1p* (Fig. 2; Sup. Fig. S3). These results are consistent with previous observations in laboratory strains engineered with the XR/XDH pathway, in which high xylose concentrations also induced the *SUC2p* and *TPS1p* biosensors (Osiro et al., 2018). However, Osiro et al. (2018) reported induction within 6 h, whereas the responses in C5TY developed more gradually over 24 h. Furthermore, population heterogeneity in their study was observed primarily in the strain lacking a functional xylose assimilation pathway, while engineered strains displayed more uniform induction of the low-glucose-responsive biosensors. Similarly, the initial reduction in *TPS1p* fluorescence observed here was previously reported in a strain unable to metabolize xylose. These differences suggest that sugar signaling dynamics may be influenced by the efficiency of xylose assimilation. Supporting this possibility, delayed *SUC2p* induction has also been reported in a laboratory strain carrying the XI pathway (Persson et al., 2023). Differences in genetic backgrounds (PE-2 versus W303-1A) and cultivation conditions (baffled shake flasks versus microtiter plates) may also contribute to the observed signaling profiles, preventing these differences from being attributed exclusively to the xylose assimilation pathway.

**Figure 3.**
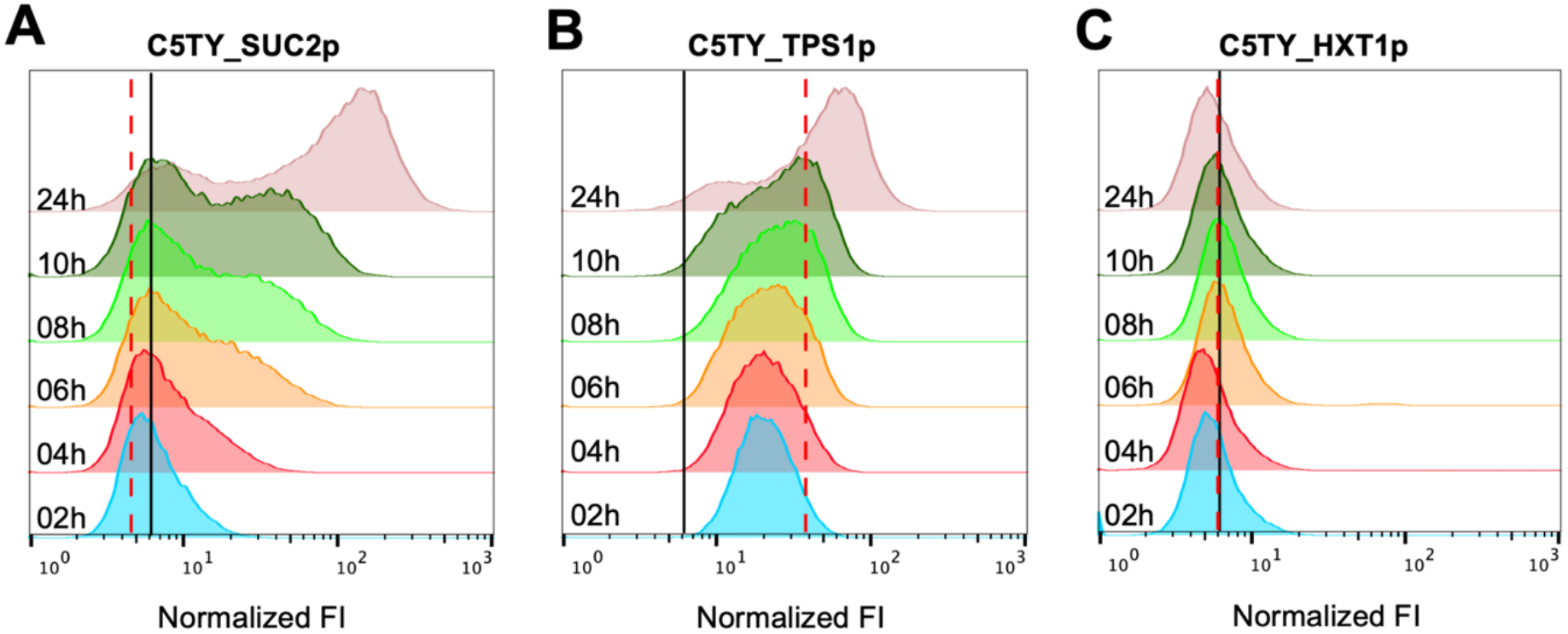
Fluorescence profiles of C5TY sugar-signaling biosensors during cultivation on xylose. Distributions of fluorescence intensity (FI), normalized by SSC-A, in C5TY strains carrying the *SUC2p* (A), *TPS1p* (B), or *HXT1p* (C) biosensors during cultivation in 50 g/L xylose. The solid black vertical line indicates the mean background fluorescence of the C5TY_YIpGFP control, while the red dashed vertical line indicates the geometric mean fluorescence at 0 h (repressing condition) for each biosensor. Cultivations were performed in two independent biological replicates, and distributions represent pooled events from both replicates.

### Oxygen availability and cultivation conditions modulate sugar-signaling dynamics

To investigate how cultivation conditions affect sugar-signaling responses, the C5TY_SUC2p and C5TY_TPS1p strains were evaluated under aerobic and anaerobic conditions and in media with different nutrient compositions (YNB-KHP, SC, and YP). During cultivation in 50 g/L xylose, anaerobic conditions resulted in a pronounced increase in *SUC2p* fluorescence compared with aerobic cultivation, whereas *TPS1p* showed a smaller change (Sup. Fig. S4A). In sealed microtiter plates containing minimal YNB-KHP medium, both biosensors exhibited heterogeneous fluorescence distributions after 6 h, particularly *SUC2p*, with distinct populations displaying different fluorescence intensities (Sup. Fig. S4B). These profiles differed from those obtained in baffled shake flasks (Fig. 3), potentially reflecting differences in oxygen availability between cultivation systems.

Medium composition also influenced the biosensor responses. In synthetic complete (SC) and rich (YP) media, *SUC2p* displayed predominantly high-fluorescence populations in xylose, whereas *TPS1p* showed less pronounced differences between xylose and no-sugar conditions (Sup. Fig. S4C and D). Notably, fluorescence was also elevated in the absence of added sugar, particularly for *SUC2p*, suggesting that nutrient availability and medium composition can influence reporter activity independently of xylose. To minimize these effects while ensuring sufficient biomass production, subsequent experiments were performed using SC medium for biomass propagation and minimal YNB-KHP medium for biosensor repression and evaluation.

### The industrial XR/XDH-engineered strain LVY142 exhibits a distinct sugar-signaling profile

To investigate whether the sugar-signaling responses observed in C5TY were conserved in strains carrying a different xylose assimilation pathway, we introduced the same biosensors into LVY142. Like C5TY, LVY142 is derived from the industrial *S. cerevisiae* PE-2 background but carries an optimized xylose reductase/xylitol dehydrogenase (XR/XDH) pathway and overexpressed *XKS1* (Santos et al., 2025).

When cultivated in YP medium containing 50 g/L xylose as the sole carbon source under microaerobic conditions, both strains exhibited similar growth profiles, although LVY142 reached a slightly higher final biomass concentration (Sup. Fig. S5A). Despite their similar performance in rich medium, marked growth differences emerged in minimal YNB-KHP medium under different oxygenation conditions (Sup. Fig. S5B and C). Under anaerobic conditions, LVY142 grew more rapidly and reached high cell densities earlier than C5TY, although both strains eventually achieved comparable biomass concentrations. In contrast, LVY142 showed limited aerobic growth, whereas C5TY grew progressively throughout cultivation. The improved anaerobic performance of LVY142 may be partly associated with its NADH-preferring xylose reductase, *XYL1.2*, from *Spathaspora passalidarum*, which supports anaerobic xylose fermentation (Cadete et al., 2016). Conversely, its limited aerobic growth may reflect reduced NADH availability under oxygenated conditions, potentially restricting the activity of the NADH-dependent xylose reductase. This could explain the contrasting behavior of LVY142 compared with other XR/XDH-engineered strains previously reported to grow aerobically on xylose (Bettiga et al., 2008; Karhumaa et al., 2007). These findings highlight the distinct physiological responses of C5TY and LVY142 under different nutritional and oxygenation conditions. During microaerobic fermentation in rich medium, LVY142 consumed xylose more rapidly than C5TY, although both strains achieved nearly complete sugar consumption at similar times (Sup. Fig. S5D). LVY142 also produced considerably more xylitol than C5TY (Sup. Fig. S5E), accompanied by a lower ethanol yield (0.457 versus 0.498 g ethanol/g xylose, respectively). These results are consistent with previous studies reporting higher xylose consumption rates in XR/XDH-engineered strains and higher ethanol yields in XI-based strains (Cunha et al., 2019; Karhumaa et al., 2007; Li et al., 2016).

We next compared the sugar-signaling responses of C5TY and LVY142 after exposure to different carbon sources in microtiter plates (Fig. 4). Because previous studies suggested that growth rate might influence signaling in XI- and XR/XDH-engineered strains (Persson et al., 2023), parallel assays were performed in phosphate-buffered saline (PBS) supplemented with the corresponding carbon sources to reduce nutrient availability and biomass accumulation. PBS reduced, but did not eliminate, biomass accumulation during 6 h of glucose exposure (Sup. Fig. S6). Most biosensors retained broadly similar response patterns in YNB-KHP and PBS, although a distinct change was observed for *TPS1p* in LVY142 (Sup. Fig. S7). These findings suggest that differences in growth alone may not fully explain the contrasting signaling profiles, while also indicating an influence of medium composition.

**Figure 4.**
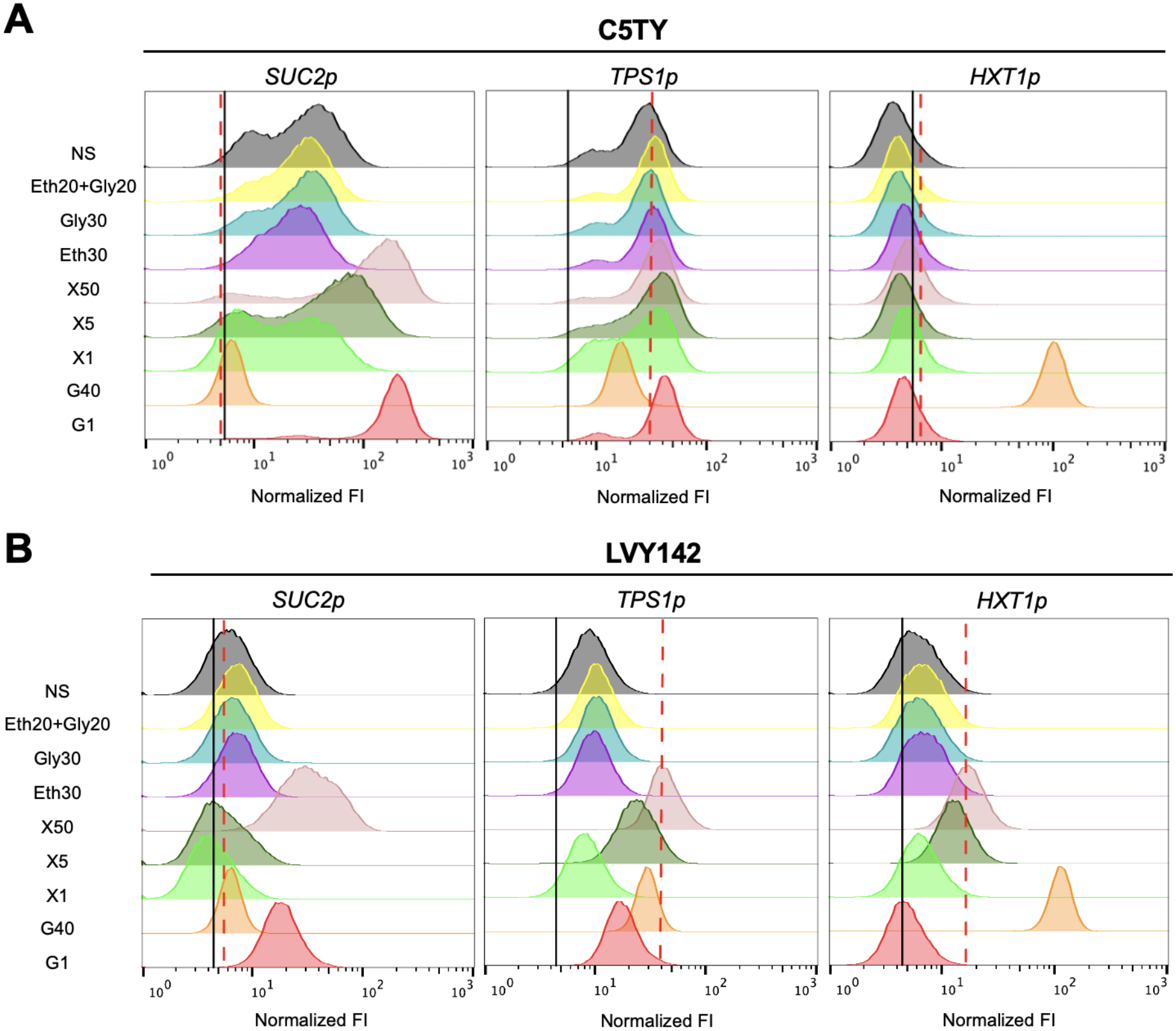
Sugar-responsive fluorescence profiles of C5TY and LVY142 under different carbon sources. Distributions of fluorescence intensity (FI), normalized by SSC-A (GFP-H/SSC-A), in the XI-engineered C5TY (A) and XR/XDH-engineered LVY142 (B) strains carrying the *SUC2p*, *TPS1p*, or *HXT1p* biosensors after 6 h of exposure to different carbon sources. The solid black vertical lines indicate the mean autofluorescence of the corresponding YIpGFP control strains, while the red dashed vertical lines represent the geometric mean fluorescence at 0 h following the repression step. Cultivations were performed in two independent biological replicates, and fluorescence distributions represent pooled events from both replicates. NS: no added sugar; Eth20+Gly20: 20 g/L ethanol and 20 g/L glycerol; Gly30: 30 g/L glycerol; Eth30: 30 g/L ethanol; X50, X5, and X1: 50, 5, and 1 g/L xylose, respectively; G40 and G1: 40 and 1 g/L glucose, respectively.

In C5TY, *SUC2p* fluorescence generally increased with xylose concentration, with the strongest response observed at 50 g/L (Fig. 4A). In contrast, LVY142 displayed a pronounced *SUC2p* response mainly at 50 g/L xylose (Fig. 4B). Ethanol and glycerol also produced elevated *SUC2p* fluorescence in C5TY, whereas LVY142 maintained substantially lower fluorescence under these conditions. A similar difference was observed in the absence of added sugar, and the overall contrast was retained in PBS (Sup. Fig. S7A and B). Although Brink et al. (2016) reported limited *SUC2p* induction under glycerol or no-sugar conditions, Borgström et al. (2022) observed similar responses, suggesting that differences in precultivation conditions may influence subsequent reporter activity.

The *TPS1p* reporter also revealed contrasting responses between the two strains (Fig. 4). In C5TY, xylose, ethanol, and glycerol produced higher fluorescence than the repression condition (high-glucose), although the responses varied across carbon sources and were generally comparable to or lower than those observed under low glucose (Fig. 4A). In LVY142, ethanol, glycerol, and the no-sugar condition resulted in relatively low fluorescence, while stronger signals were observed at 5 and 50 g/L xylose (Fig. 4B). Notably, LVY142 displayed greater *TPS1p* fluorescence at 40 g/L than at 1 g/L glucose in YNB-KHP, contrary to the expected low-glucose-responsive pattern. However, both signals remained below or close to the initial repression-state fluorescence. In PBS, *TPS1p* fluorescence at 1 g/L glucose was slightly higher than at 40 g/L, partially restoring the expected relative response without a pronounced induction above the initial level (Sup. Fig. S7D). Thus, the *TPS1p* response in LVY142 was particularly sensitive to the assay medium.

Unlike C5TY, LVY142 also showed a modest shift toward higher *HXT1p* fluorescence in the presence of xylose, most noticeably at 50 g/L, relative to the no-sugar condition (Fig. 4B). This response was also apparent in PBS (Sup. Fig. S7F). Although *HXT1* expression is primarily regulated through the Snf3p/Rgt2p pathway, additional inputs, including PKA activity, can contribute to its full induction (Bisson et al., 2016). Overall, the results demonstrate that LVY142 exhibits sugar-responsive transcriptional profiles distinct from those of the XI-engineered C5TY strain. Whether these differences arise from the heterologous xylose assimilation pathways or from other genetic and physiological differences between the strains remains unresolved.

### Mutations in *YFH1* reshape sugar-responsive transcription across carbon sources

After characterizing the sugar-signaling responses of the parental C5TY strain, we investigated whether mutations previously associated with improved xylose consumption could also alter these regulatory responses. We analyzed C5TY-derived mutant strains generated in previous studies, including strains carrying deletions of *ZWF1*, encoding glucose-6-phosphate dehydrogenase, and *CLN3*, encoding a G1 cyclin involved in cell-cycle regulation (Santos et al., 2026). Additionally, we examined strains carrying either a deletion or a point mutation in *YFH1*, encoding the yeast frataxin homolog involved in mitochondrial iron-sulfur cluster biogenesis, and a *YPR1^V166D^* substitution, affecting an NADPH-dependent aldo-keto reductase (unpublished data).

The *SUC2p*, *TPS1p*, and *HXT1p* biosensors, together with the YIpGFP control construct, were integrated into the mutant backgrounds as described above. The resulting strains were evaluated under different carbon source conditions using microtiter plates. To account for differences in baseline fluorescence among strains, biosensor responses were expressed as log2 fold changes relative to the corresponding repressing glucose condition (40 g/L glucose for *SUC2p* and *TPS1p*; 1 g/L glucose for *HXT1p*) (Fig. 5). The underlying fluorescence data are provided in Supplementary Table S2.

**Figure 5.**
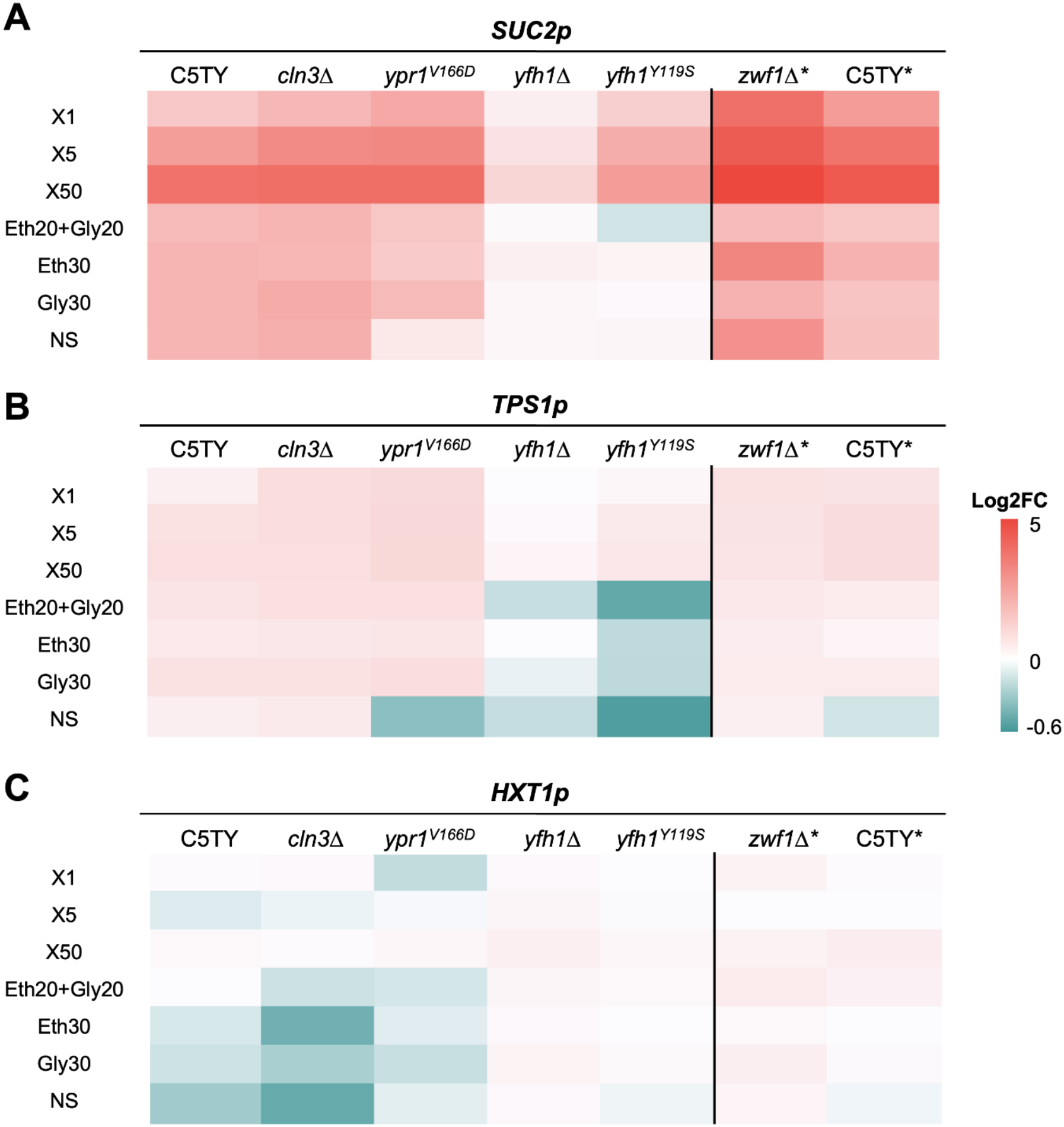
Effects of mutations associated with improved xylose utilization on sugar-responsive transcriptional profiles. Heatmaps showing the mean log2 fold change in fluorescence of the *SUC2p* (A), *TPS1p* (B), and *HXT1p* (C) biosensors after 6 h of exposure to different carbon sources, relative to the corresponding repressing glucose condition (40 g/L glucose for *SUC2p* and *TPS1p*; 1 g/L glucose for *HXT1p*). Values represent the means of two independent biological replicates. The *zwf1Δ* mutant and its corresponding parental control (C5TY), indicated by asterisks, were cultivated in YNB-KHP medium supplemented with methionine to compensate for the auxotrophy caused by *ZWF1* deletion. NS: no added sugar; Eth20+Gly20: 20 g/L ethanol and 20 g/L glycerol; Eth30: 30 g/L ethanol; Gly30: 30 g/L glycerol; X50, X5, and X1: 50, 5, and 1 g/L xylose, respectively.

Overall, the *cln3Δ* and *ypr1^V166D^* mutants displayed relatively modest changes in their biosensor profiles compared with C5TY, although *ypr1^V166D^* showed reduced *SUC2p* and *TPS1p* responses in the absence of added sugar (Fig. 5A and B). The *zwf1Δ* mutant generally preserved the parental response patterns but exhibited higher *SUC2p* induction under several conditions. Because deletion of *ZWF1* causes methionine auxotrophy, this mutant was evaluated in YNB-KHP supplemented with methionine and compared with a similarly supplemented C5TY control (C5TY). The overall *SUC2p* response pattern was maintained, despite differences in induction magnitude (Fig. 5A). In contrast, mutations in *YFH1* produced the most pronounced alterations in sugar-responsive transcription. Both *yfh1Δ* and *yfh1^Y119S^* displayed substantially reduced *SUC2p* and *TPS1p* responses compared with C5TY, particularly in ethanol, glycerol, and no-sugar conditions (Fig. 5A and B). Under several of these conditions, reporter fluorescence was comparable to or lower than that observed under the corresponding repressing glucose condition. Reduced responses were also observed in xylose, particularly in *yfh1Δ*, although some *SUC2p* induction was retained at higher xylose concentrations. In contrast, changes in *HXT1p* were generally less pronounced (Fig. 5C). These findings indicate that mutations affecting Yfh1p function substantially alter the transcriptional responses associated with glucose repression and nutrient signaling.

One possible explanation for these responses is the association between Yfh1p deficiency and impaired mitochondrial respiration, which can compromise the utilization of non-fermentable carbon sources such as glycerol (Babcock et al., 1997; Wilson & Roof, 1997). The reduced *SUC2p* induction observed under these conditions is consistent with impaired SNF1-dependent derepression, as the SNF1/Mig1p pathway plays a central role in regulating the utilization of alternative carbon sources (Santangelo, 2006; Turcotte et al., 2010). Moreover, reduced SNF1 activity could potentially favor increased PKA signaling, consistent with the decreased *TPS1p* fluorescence and modest changes in *HXT1p* observed in these mutants. However, these biosensor responses do not directly establish changes in SNF1 or PKA activity. Previous studies of *ISU1*, which encodes a scaffold protein involved in mitochondrial iron-sulfur cluster biogenesis, have also revealed connections between this process and carbon metabolism. Mutations in *ISU1* were associated with altered expression of genes involved in respiration, glucose repression, and gluconeogenesis, although the responses depended on the genetic background and cultivation conditions (Sato et al., 2016; Palermo et al., 2021). These findings suggest that perturbations affecting mitochondrial iron-sulfur cluster biogenesis can reshape cellular metabolic and regulatory responses. In the present study, the reduced activity of sugar-responsive promoters in *YFH1* mutants, particularly under non-fermentable carbon conditions, is consistent with a shift in SNF1/PKA-associated regulation, potentially linking mitochondrial dysfunction to altered carbon source utilization.

### Real-time monitoring reveals altered SUC2p reporter dynamics in the *yfh1^Y119S^* mutant during xylose fermentation

To further investigate how *YFH1* mutations affect sugar signaling during xylose fermentation, we selected the *yfh1^Y119S^* mutant and the parental C5TY strain for real-time monitoring using the *SUC2p* biosensor. The *yfh1^Y119S^* mutant was selected because it retained a more pronounced *SUC2p* response than the deletion mutant, which showed reduced induction even under low-glucose conditions, and exhibited superior growth and fermentative performance. Fluorescence and cell growth were monitored using an automated onCyt OC-300 sampling system (onCyt Microbiology) coupled to a BD Accuri C6 Plus flow cytometer (BD Biosciences) and the onSpec spectrophotometer developed at Lund University. This integrated platform enabled simultaneous monitoring of biosensor fluorescence and biomass accumulation throughout xylose fermentation.

Both strains exhibited an initial increase in *SUC2p* fluorescence, although the first fluorescence peak in C5TY was approximately twofold higher than that observed in *yfh1^Y119S^* (Fig. 6A and B). Following this initial response, C5TY fluorescence declined before increasing again between approximately 48 and 100 h, during a period of limited growth and relatively slow xylose consumption (Fig. 6A and C). In contrast, *yfh1^Y119S^* displayed a progressive decline in fluorescence after the initial peak, coinciding with an earlier onset of rapid growth and xylose consumption (Fig. 6B and D). These results indicate that the *YFH1* point mutation altered the dynamics of *SUC2p* activation during the transition to active xylose fermentation. A similar reduction in *SUC2* expression was previously reported in an *ISU1* deletion mutant (Palermo et al., 2021), suggesting that perturbations in mitochondrial iron-sulfur cluster biogenesis may influence glucose-repression-associated transcriptional responses.

**Figure 6.**
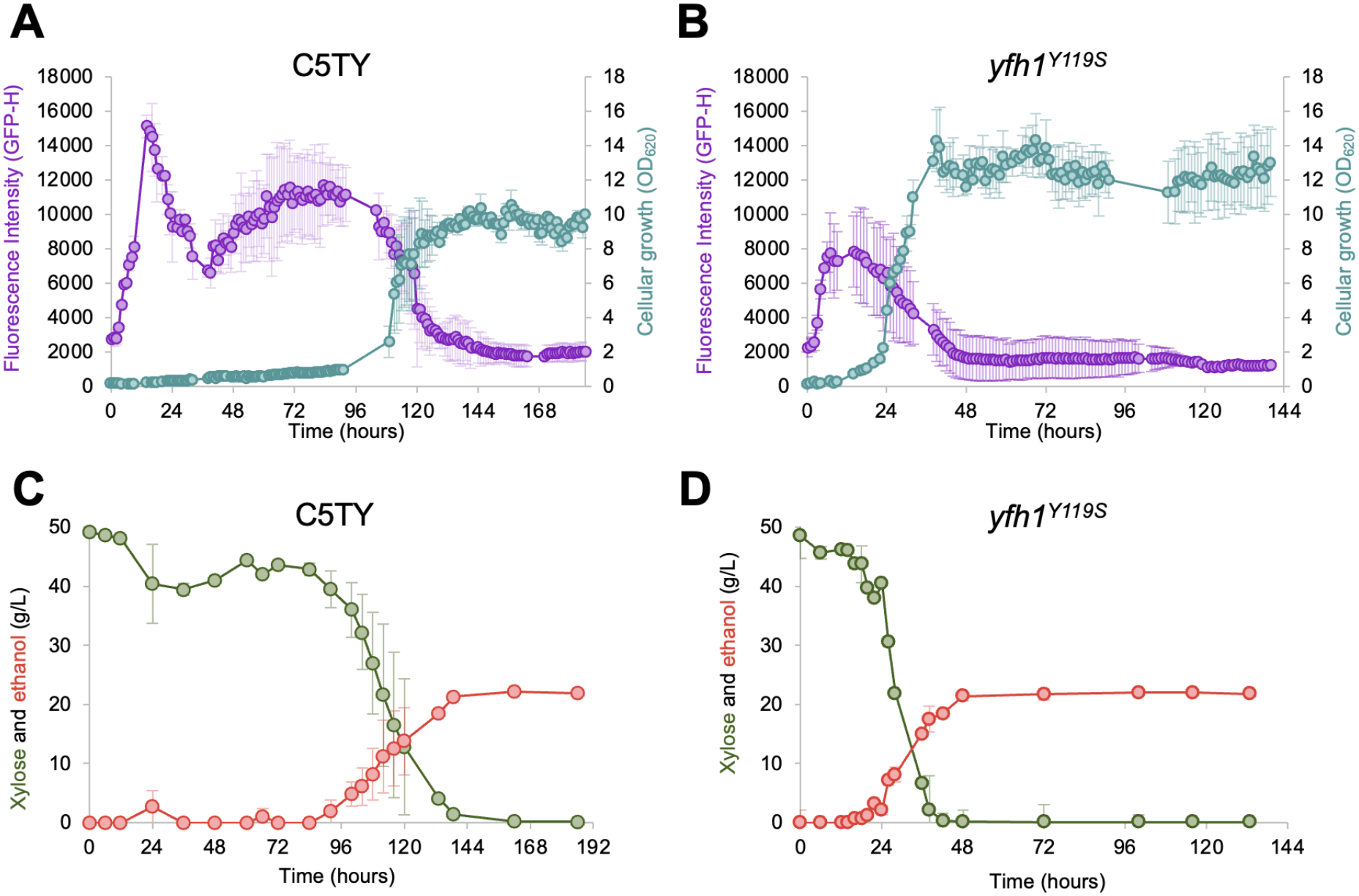
Real-time monitoring of SUC2p fluorescence, cell growth, and xylose fermentation in C5TY and the *yfh1^Y119S^* mutant. Fluorescence intensity (purple) represents the geometric mean of GFP-H fluorescence, while cell growth (teal) is expressed as OD₆₂₀, measured simultaneously using online flow cytometry and spectrophotometry in C5TY (A) and *yfh1^Y119S^* (B). Xylose consumption (green) and ethanol production (red) during fermentation are shown for C5TY (C) and *yfh1^Y119S^* (D). Fermentations were performed using 50 g/L xylose as the sole carbon source in two independent biological replicates. Error bars represent standard deviations.

The decline in *SUC2p* fluorescence coincided with increased xylose consumption and ethanol production in both strains, although these transitions occurred considerably earlier in *yfh1^Y119S^* (Fig. 6). While the mutant consumed nearly all available xylose within approximately 48 h, C5TY required approximately 150 h. This relationship between reporter activity and fermentation state is consistent with previous studies suggesting that intracellular metabolic intermediates contribute to sugar signaling (Borgström et al., 2022; Peeters et al., 2017). Interestingly, neither strain exhibited a pronounced re-induction of *SUC2p* following xylose depletion, suggesting that decreasing xylose availability alone is insufficient to trigger a renewed strong reporter response.

These observations suggest that the reduced initial *SUC2p* induction in *yfh1^Y119S^* may reflect attenuated or delayed SNF1-associated signaling, potentially prolonging a glycolytic-like metabolic state during the initial exposure to xylose. In this scenario, cells could initiate xylose metabolism before undergoing the full regulatory remodeling typically associated with glucose depletion, including SNF1 activation and PKA downregulation. Such a delay could favor the formation of glycolytic intermediates from xylose metabolism, which may reinforce intracellular sugar-signaling pathways and support more efficient xylose fermentation.

Overall, these results support the hypothesis that metabolic rewiring can help partially bypass the initial non-fermentable-carbon-like response to xylose in engineered yeast. In this context, reducing or delaying the early SNF1-associated response during the lag phase may represent a promising strategy to improve xylose fermentation, potentially complementing approaches involving PKA activation (Myers et al., 2019; Osiro et al., 2019).

## Conclusions

This study established and validated a biosensor-based platform to investigate sugar signaling in industrial *S. cerevisiae* strains derived from the PE-2 background. Using this platform, we demonstrated that sugar-signaling responses are influenced by cultivation conditions, including medium composition and oxygen availability, highlighting the interplay between sugar sensing and broader cellular regulatory processes. Comparisons between the XI-engineered C5TY and XR/XDH-engineered LVY142 strains further revealed distinct signaling profiles despite their shared industrial background and ability to efficiently ferment xylose. These findings indicate that sugar-signaling responses cannot be readily extrapolated between xylose-fermenting strains and may depend on both their metabolic and genetic characteristics. The analysis of mutations associated with improved xylose consumption further revealed a connection between cellular metabolism and sugar signaling. Among the mutants investigated, *YFH1* variants showed the most pronounced alterations, particularly under non-fermentable carbon conditions, where reduced *SUC2p* and *TPS1p* induction suggested changes in SNF1/Mig1p- and cAMP/PKA-associated regulatory responses. Real-time monitoring of the *yfh1^Y119S^* mutant further revealed that attenuated early *SUC2p* induction was associated with a faster transition to active xylose fermentation. This observation supports the hypothesis that reducing or delaying the initial SNF1-associated response may allow cells to initiate xylose metabolism before fully activating regulatory programs associated with carbon limitation, potentially favoring the formation of glycolytic intermediates and reinforcing intracellular sugar signaling. Overall, our findings suggest that although engineered *S. cerevisiae* strains can respond to xylose, these responses do not fully reproduce glucose-like signaling and vary according to their genetic and metabolic background. Modulating these regulatory responses through genetic adaptations may therefore represent a promising strategy to improve xylose fermentation in industrial yeast.

## Materials and Methods

### Strains and growth conditions

For biosensor characterization in an industrial yeast background, we used C5TY, a strain derived from the industrial *S. cerevisiae* PE-2 background and engineered for xylose utilization. This strain carries 36 copies of the *xylA* gene from *Orpinomyces* sp., overexpresses *XKS1*, *TAL1*, *RKI1*, *TKL1*, and *RPE1*, and harbors deletions of *GRE3* and *URA3* (Santos et al., 2016). C5TY has previously been used as a platform to investigate mutations associated with improved xylose consumption (Santos et al., 2026; Palermo et al., 2021). C5TY-derived strains carrying deletions or point mutations in *YFH1* and *YPR1* (unpublished data), as well as deletions of *ZWF1* and *CLN3* (Santos et al., 2026), were analyzed to investigate their effects on sugar-signaling responses. Additionally, LVY142, a PE-2-derived strain carrying an optimized oxido-reductive pathway comprising the NADH-preferring xylose reductase *XYL1.2* and overexpression of *XYL2* and *XKS1* (Santos et al., 2025), was included to compare the signaling responses of strains with different heterologous xylose assimilation pathways. All strains used for biosensor integration are listed in Table 1.

Yeast nitrogen base (YNB) medium containing 6.7 g/L YNB without amino acids and 20 g/L glucose, buffered with 50 mM potassium hydrogen phthalate (KHP; pH 5.5), was used for cell cultivation prior to biosensor assays. Synthetic complete (SC) medium was prepared by supplementing YNB-KHP with adenine, arginine, histidine, leucine, lysine, methionine, phenylalanine, threonine, tryptophan, and tyrosine, as described by Sherman (2002). Rich yeast extract–peptone–dextrose (YPD) medium, containing 10 g/L yeast extract, 20 g/L gelatin peptone, and 20 g/L glucose, was used for routine cultivation. For solid media, 20 g/L agar was added.

### Strain construction

The fluorescent biosensors were integrated into the yeast genome using the CRISPR/Cas9 EasyClone-MarkerFree toolkit developed by Jessop-Fabre et al. (2016). Initially, yeast strains were transformed with plasmid pCfB2312, expressing Cas9, and selected on YPD medium supplemented with 200 mg/L G418. Plasmid pCfB3035, containing the X-4 upstream and downstream homology regions, was used as a template to amplify the targeting fragments for integration into the intergenic X-4 site on chromosome X (Chr X: 236336– 237310). The reporter plasmids YIpGFP-HXT1p, YIpGFP-SUC2p, and YIpGFP-TPS1p (Brink et al., 2016), containing promoters associated with the Snf3p/Rgt2p (*HXT1p*), SNF1/Mig1p (*SUC2p*), and cAMP/PKA (*TPS1p*) signaling pathways, respectively, were linearized using the restriction enzyme AatII. In a second transformation step, strains expressing Cas9 were cotransformed with the gRNA plasmid pCfB3042, the linearized reporter construct, and the X-4 targeting fragments to promote stable integration of the biosensors at the designated genomic locus. The YIpGFP control construct was integrated using the same approach. Transformants were selected on YPD medium containing 200 mg/L G418 and 100 mg/L nourseothricin.

All yeast transformations were performed according to Gietz and Schiestl (2007), with the addition of dimethyl sulfoxide (DMSO) before heat shock, as described by Hill et al. (1991). Correct genomic integration was verified by colony PCR (Bergkessel & Guthrie, 2013). Following verification, strains were subjected to two successive cultivation steps in YPD medium without antibiotics to promote the loss of the Cas9 and gRNA plasmids.

### Cultivation conditions for flow cytometry

The strains were initially pre-cultivated for 10 h at 30 °C and 180 rpm in baffled shake flasks containing 25 mL of minimal YNB-KHP or SC medium to obtain sufficient biomass. Subsequently, cells were cultivated for 14 h at 30 °C and 180 rpm in YNB-KHP medium supplemented with the repressing glucose concentration for each biosensor, 40 g/L glucose for *SUC2p* and *TPS1p*, or 5 g/L glucose for *HXT1p*. Cultures were inoculated at an initial optical density (OD_620_) of 0.05, increased to 0.1 for strains exhibiting poor growth in YNB-based medium (LVY142, *yfh1Δ*, *yfh1^Y119S^*, and *zwf1Δ*). For experiments comparing different media, precultivation and repression were performed using the specified medium (YNB-KHP, SC, or YP).

Following the repression step, cells were washed with deionized water and inoculated into baffled shake flasks containing YNB-KHP medium supplemented with the indicated carbon sources, at an initial OD_620_ of 0.5. Cultures were incubated at 30 °C and 180 rpm. For anaerobic cultivation, cells were inoculated into vials sealed with aluminum crimp seal. Before inoculation, the medium was sparged with nitrogen through an inlet port equipped with a 0.22 µm sterile filter for at least 2 h. For microtiter plate experiments, cells were inoculated at an initial OD_620_ of 0.4 in the specified medium, with a final culture volume of 200 µL per well, and incubated at 30 °C and 900 rpm for 6 h. For experiments evaluating the influence of reduced nutrient availability, phosphate-buffered saline (PBS) supplemented with the indicated carbon sources was used instead of YNB-KHP under the same microtiter plate conditions.

### Flow cytometry

Single-cell fluorescence intensity (FI) was measured using a MACSQuant VYB flow cytometer (Miltenyi Biotec), with excitation at 488 nm and fluorescence detection through a 525/50 nm bandpass filter. Before analysis, cells were diluted in PBS to approximately OD_620_ = 0.2 and stained with propidium iodide (PI). Two independent biological replicates were analyzed for each experiment, with 20,000 events collected per sample. Strains carrying the promoterless YIpGFP control construct were used to assess cellular autofluorescence. Flow cytometry data were analyzed, and fluorescence histograms were generated using FlowJo software. Where indicated, fluorescence intensity was normalized by side scatter area (SSC-A) using the GFP-H/SSC-A ratio to account for variation associated with cellular scatter properties. For comparisons of mutant strains, biosensor responses were expressed as log_2_ fold changes relative to the corresponding repressing glucose condition (40 g/L glucose for *SUC2p* and *TPS1p*; 1 g/L glucose for *HXT1p*).

### Automated flow cytometry

Real-time fluorescence monitoring was performed using an onCyt OC-300 automated sampling system (onCyt Microbiology) coupled to a BD Accuri C6 Plus flow cytometer (BD Biosciences). The system was integrated with onSpec, a spectrophotometer developed at the Division of Biotechnology and Applied Microbiology, Lund University, enabling online measurements of optical density.

For these experiments, YNB-KHP medium containing 50 g/L xylose was supplemented with 100 µM ferrous sulphate (FeSO_4_), as previously reported to improve xylose consumption in this genetic background (Santos et al., 2016). Cultivations were performed in bottles under microaerobic conditions. Manual samples were collected for OD_620_ measurements to validate the onSpec readings and for metabolite quantification by HPLC. Cell dry weight was determined at the end of fermentation for both strains and biological replicates.

### Fermentation conditions

Overnight cultures grown in YPD medium were used as inocula for fermentation assays. Cells were harvested, washed, and inoculated into the fermentation media at an initial OD_620_ of 1. Microaerobic fermentations were performed in 100 mL bottles containing 70 mL of YP medium supplemented with 50 g/L xylose (YPX 5%).

Anaerobic fermentations were carried out in 65 mL vials containing 50 mL of YNB-KHP medium supplemented with 50 g/L xylose, ergosterol, and Tween 80. Before inoculation, the medium was sparged with nitrogen through an inlet port equipped with a 0.22 µm sterile filter for at least 2 h, and the vials were sealed with aluminum crimp seal. Aerobic fermentations were performed in 250 mL baffled shake flasks containing 25 mL of YNB-KHP medium supplemented with 50 g/L xylose, using foam stoppers to allow gas exchange. Experiments were performed using biological replicates, and samples were collected throughout fermentation for optical density measurements and metabolite analysis by HPLC.

### Analytical methods

Cell growth was monitored by measuring optical density at 620 nm (OD_620_) using an Ultrospec 2100 pro UV/Visible spectrophotometer (Amersham Biosciences, Buckinghamshire, United Kingdom). Concentrations of xylose, xylitol, glycerol, acetate, and ethanol were determined by high-performance liquid chromatography (HPLC) using a Waters chromatographic system (Milford, MA, USA) equipped with a Rezex ROA-Organic Acid column (Phenomenex) maintained at 60 °C. The mobile phase consisted of 5 mM sulfuric acid (H_2_SO_4_), delivered at a flow rate of 0.6 mL/min.

## Acknowledgements

We are thankful to Fundação de Amparo à Pesquisa do Estado de São Paulo (FAPESP, Grant Numbers: 2017/05078-9, 2020/07918-7, 2022/08092-0, 2020/02936-7) and Serrapilheira Institute (Grant Number: Serra-1708-16205). This study was financed in part by the Coordenação de Aperfeiçoamento de Pessoal de Nível Superior-Brasil (CAPES) - Finance Code 001. BioRender was used to create Figure 1.

## Author contributions

G.C.L.P. and V.C.P. designed and performed the experiments. G.C.L.P. wrote the original draft of the manuscript. L.V.S. and M.F.G.G. contributed to the study design, supervised the research, acquired funding, and reviewed the manuscript. All authors read and approved the final manuscript.

## Use of generative AI

During the preparation of this manuscript, the authors used generative AI for grammar checking. No AI-generated images were used to represent experimental data. Following the use of these tools, the authors carefully reviewed and edited all AI-assisted content and take full responsibility for the content of the manuscript.

