## Supplementary information for "Exploring sugar signaling dynamics in industrial yeast strains with enhanced xylose metabolism"

**Supplementary Figures**

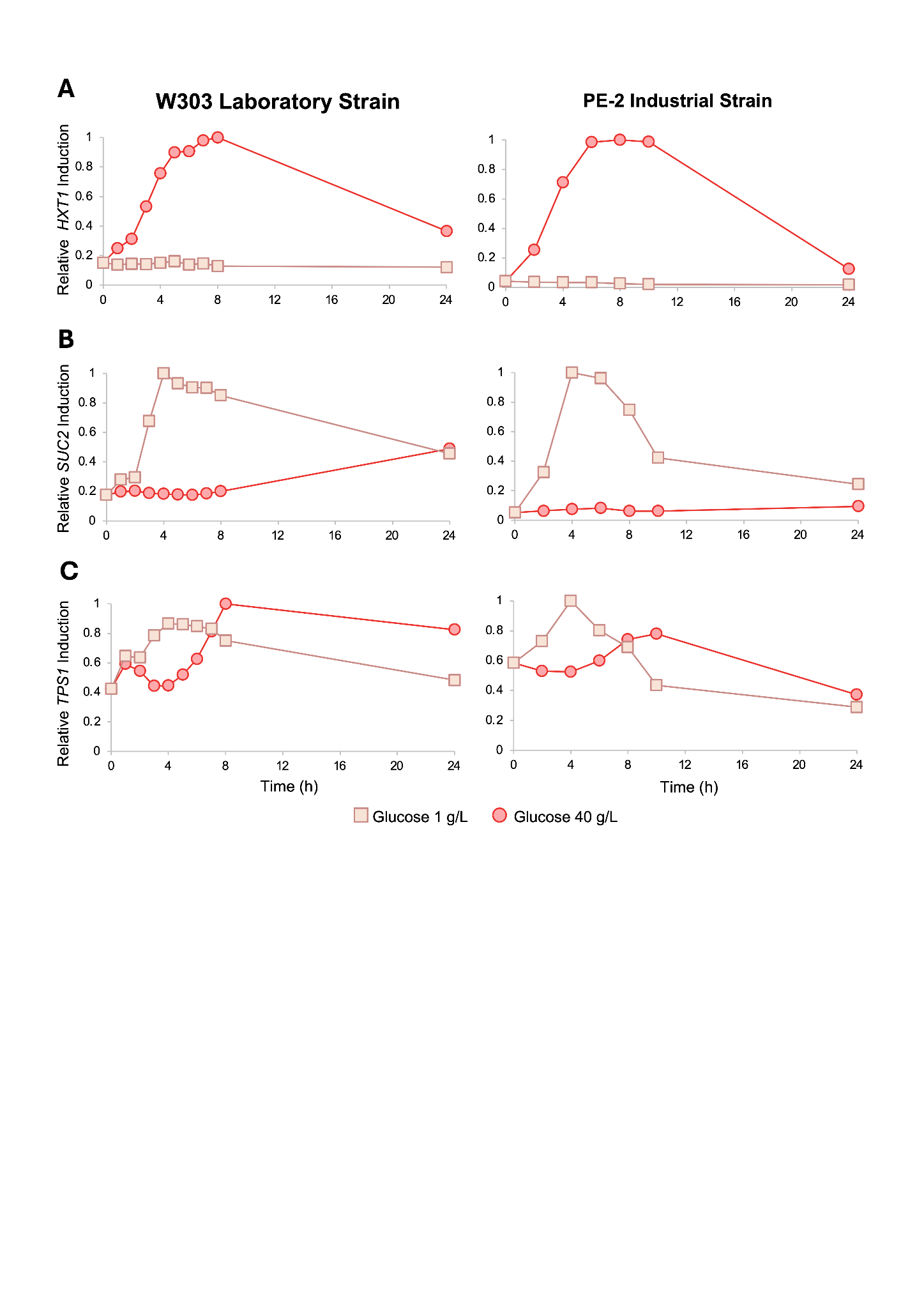
**Supplementary Figure S1. Comparison of glucose-responsive biosensor profiles between laboratory and industrial yeast backgrounds.** Relative induction profiles of the HXT1p (A), SUC2p (B), and TPS1p (C) biosensors in the industrial PE-2-derived C5TY strain (right) compared with those previously reported for the laboratory W303 background (left; Brink et al., 2016). Biosensor responses were monitored under low (1 g/L) and high (40 g/L) glucose concentrations.

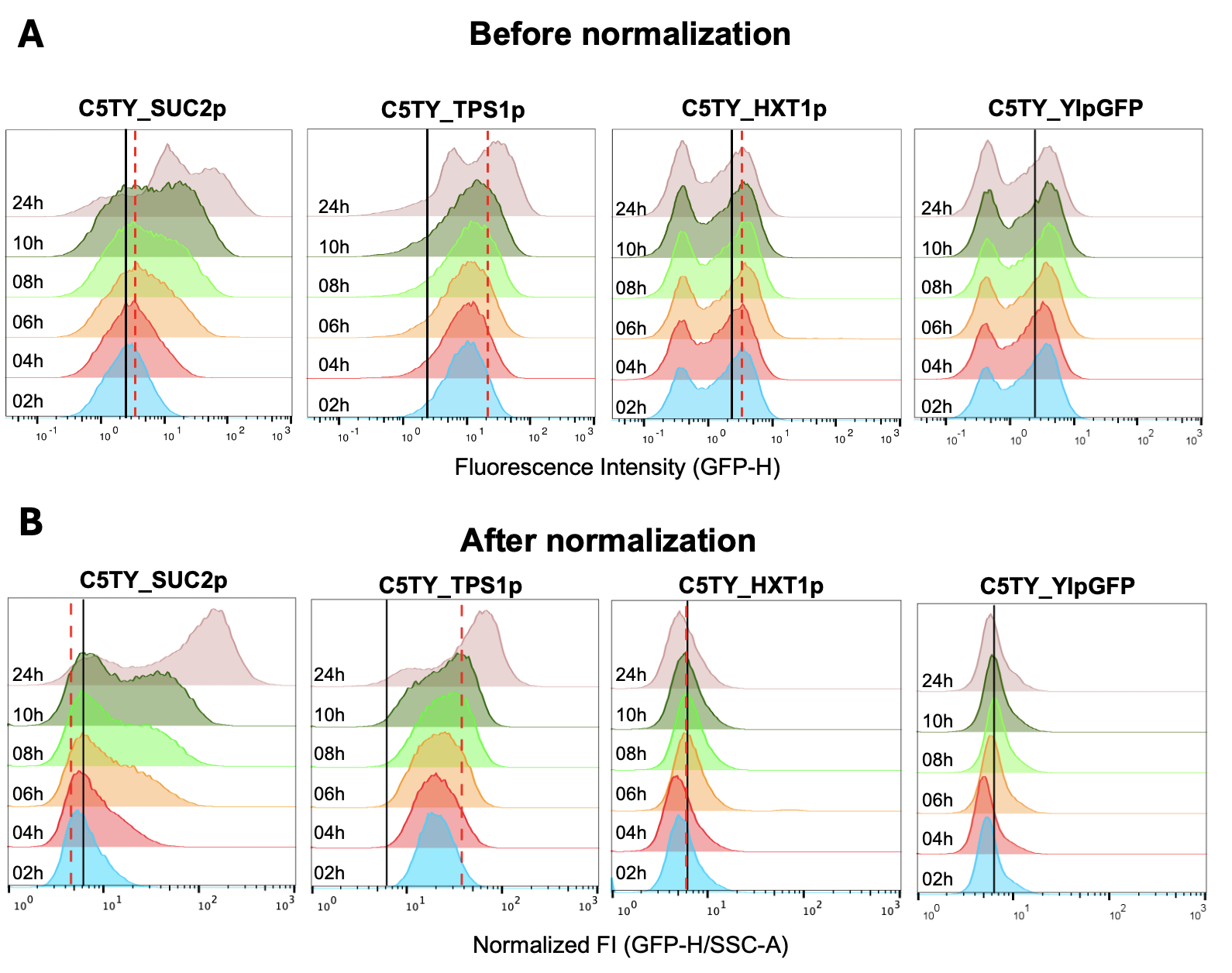
**Supplementary Figure S2. Fluorescence distributions of C5TY biosensor strains during cultivation on xylose, before and after normalization.** Fluorescence intensity distributions of C5TY strains carrying the SUC2p, TPS1p, and HXT1p biosensors, or the YIpGFP control, during cultivation in 50 g/L xylose, before (A) and after (B) normalization by SSC-A (GFP-H/SSC-A). The solid black vertical line indicates the mean background fluorescence of the C5TY_YIpGFP control, while the red dashed vertical line indicates the geometric mean fluorescence at 0 h for each biosensor. Cultivations were performed in two independent biological replicates, and fluorescence distributions represent pooled events from both replicates.

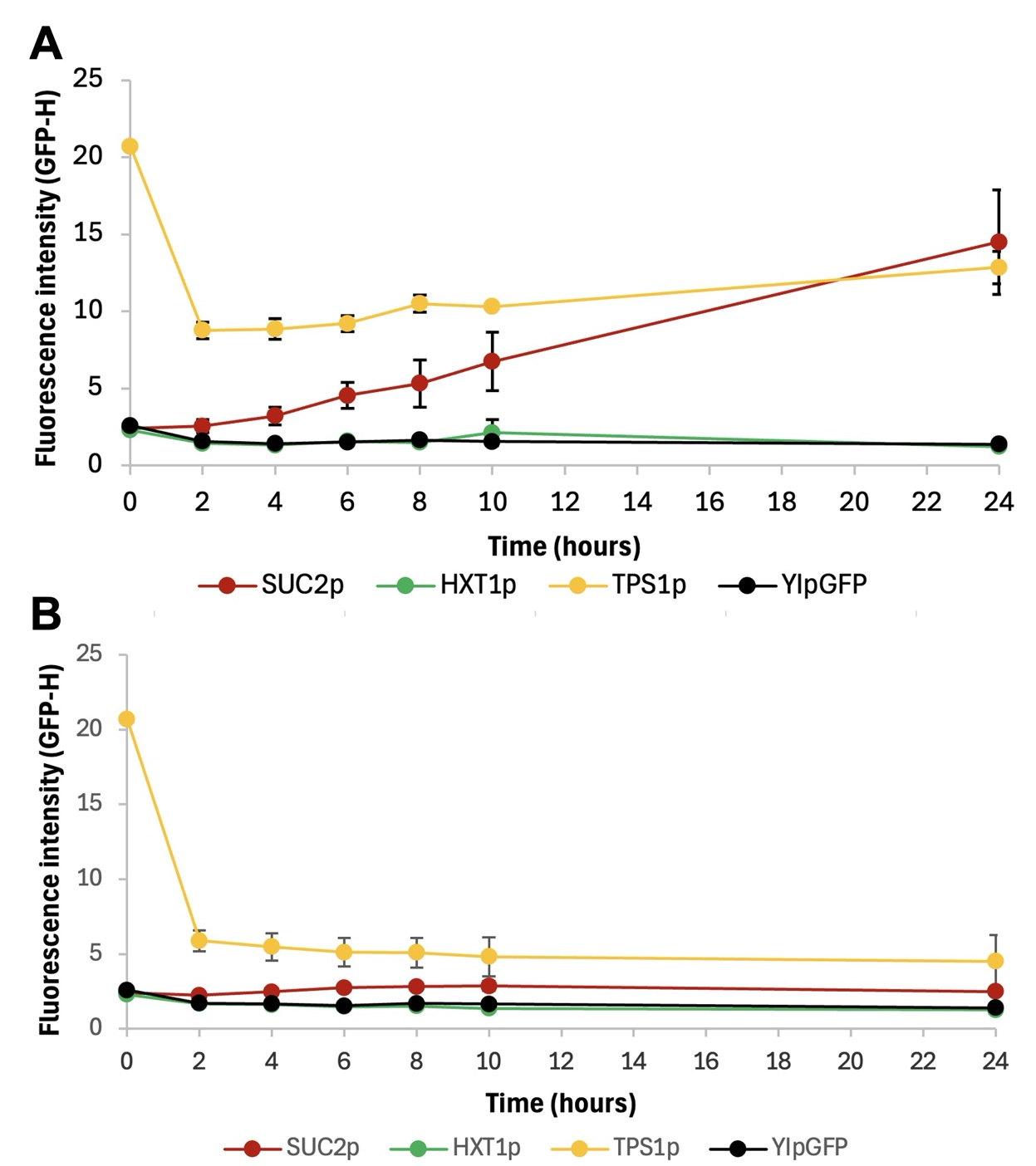

**Supplementary Figure S3. Fluorescence profiles of the C5TY sugar-signaling biosensors during cultivation with and without xylose.** Fluorescence intensity represents the geometric mean of GFP-H fluorescence in C5TY strains carrying the SUC2p, HXT1p, or TPS1p biosensors, or the YIpGFP control, during cultivation in YNB medium supplemented with 50 g/L xylose (A) or without added sugar (B) over 24 h. Cultivations were performed in two independent biological replicates, and error bars represent standard deviations.

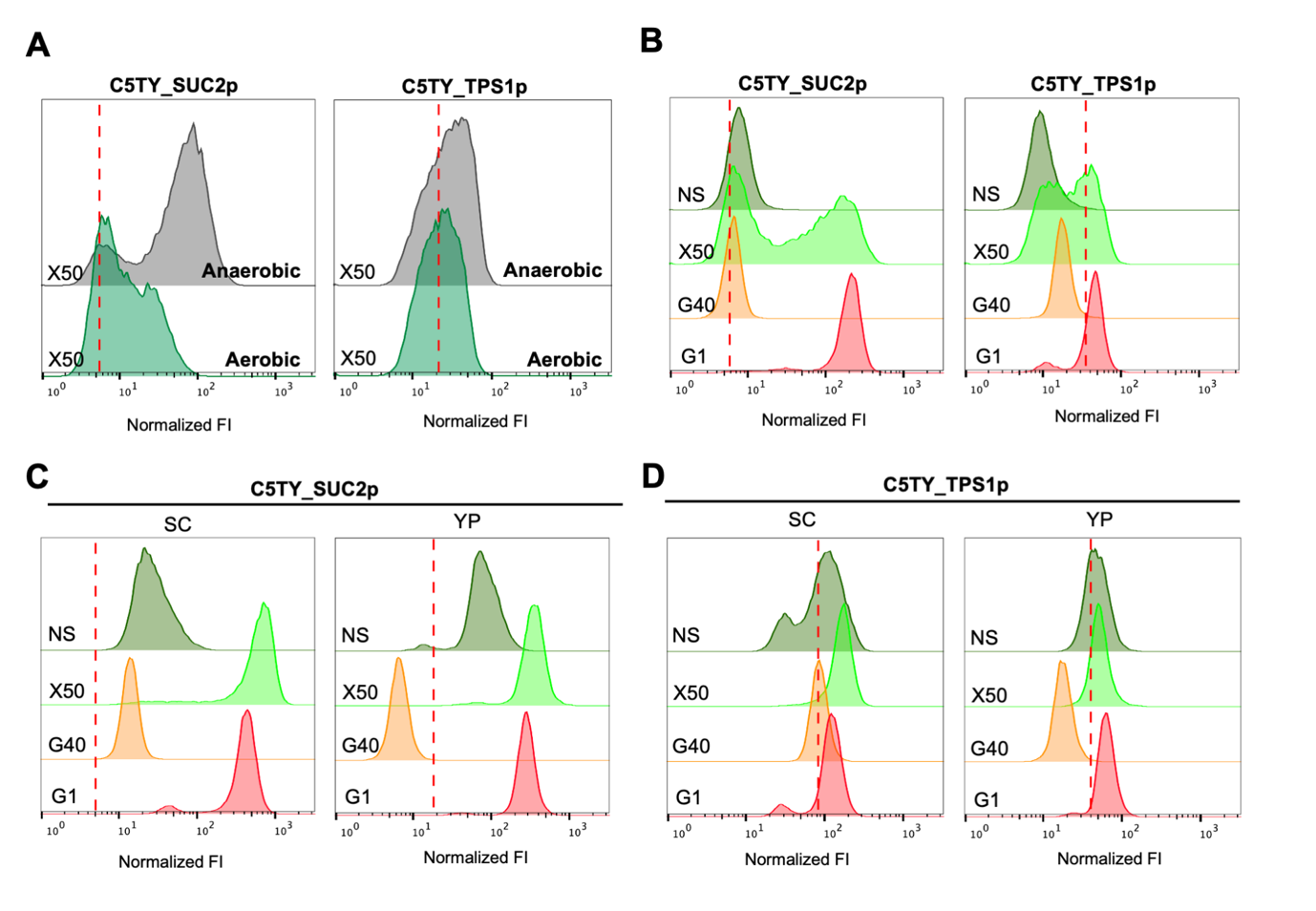
**Supplementary Figure S4. Effects of cultivation conditions and medium composition on sugar-signaling biosensor fluorescence.** Distributions of fluorescence intensity (FI), normalized by SSC-A (GFP-H/SSC-A), in C5TY strains carrying the SUC2p and TPS1p biosensors under different cultivation conditions. (A) Comparison of aerobic and anaerobic cultivation in 50 g/L xylose. (B) Biosensor responses in YNB-KHP medium using sealed microtiter plates. (C, D) Responses of SUC2p (C) and TPS1p (D) in synthetic complete (SC) and yeast extract-peptone (YP) media. Fluorescence distributions were measured after 6 h of cultivation. The red dashed vertical lines indicate the geometric mean fluorescence at 0 h following the repression step. NS, no added sugar; X50, 50 g/L xylose; G40, 40 g/L glucose; G1, 1 g/L glucose.

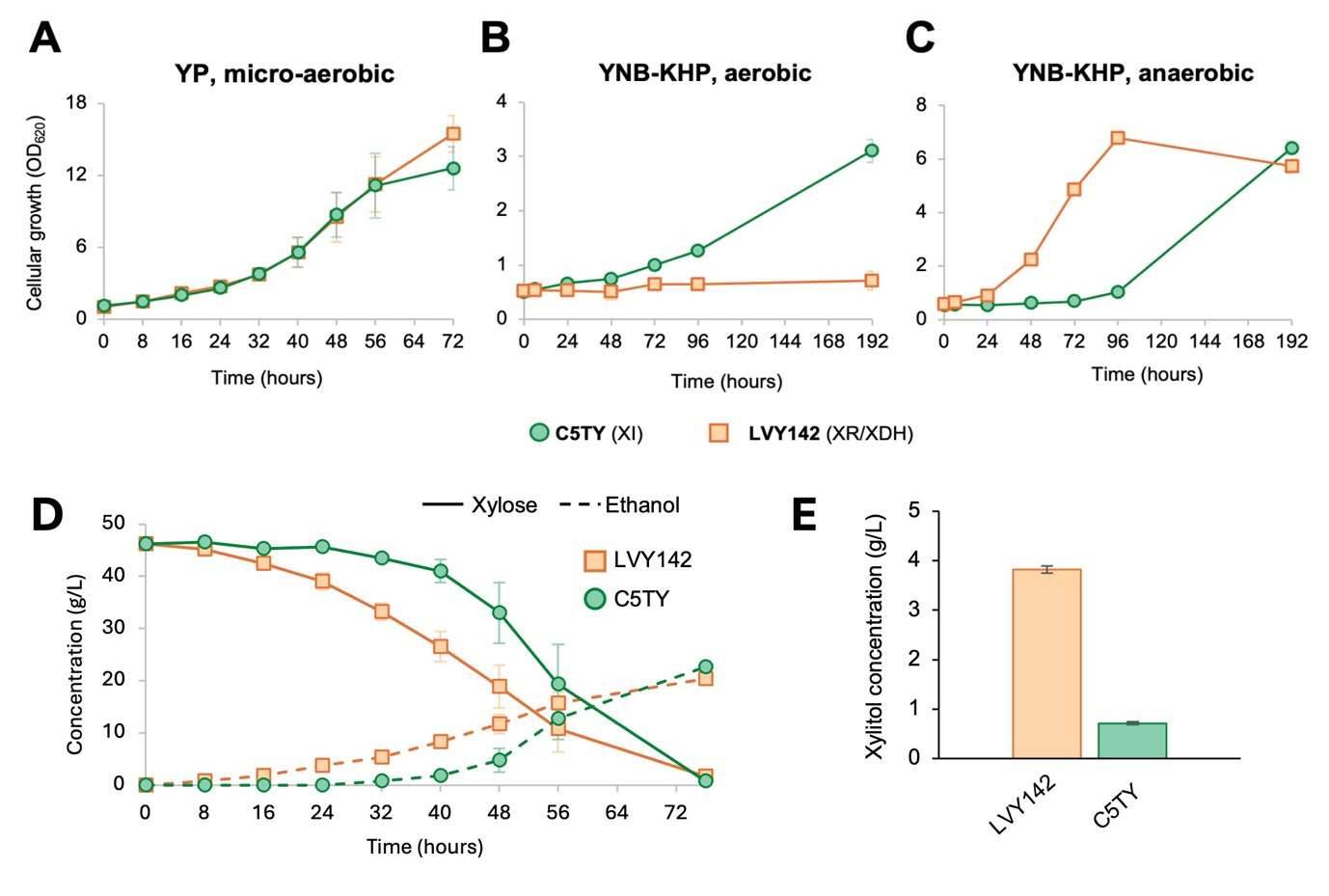

**Supplementary Figure S5. Fermentative performance of the XI-engineered C5TY and XR/XDH-engineered LVY142 strains under different cultivation conditions.** Cell growth (OD620) was monitored during cultivation in 50 g/L xylose as the sole carbon source under (A) microaerobic conditions in YP medium, (B) aerobic conditions in YNB-KHP medium using baffled shake flasks, and (C) anaerobic conditions in YNB-KHP medium using sealed vials flushed with nitrogen before inoculation. (D) Xylose consumption (solid lines) and ethanol production (dashed lines) during cultivation in YP medium containing 50 g/L xylose. (E) Xylitol concentrations measured at the end of fermentation (72 h). Fermentations were performed in two independent biological replicates, and error bars represent standard deviations.

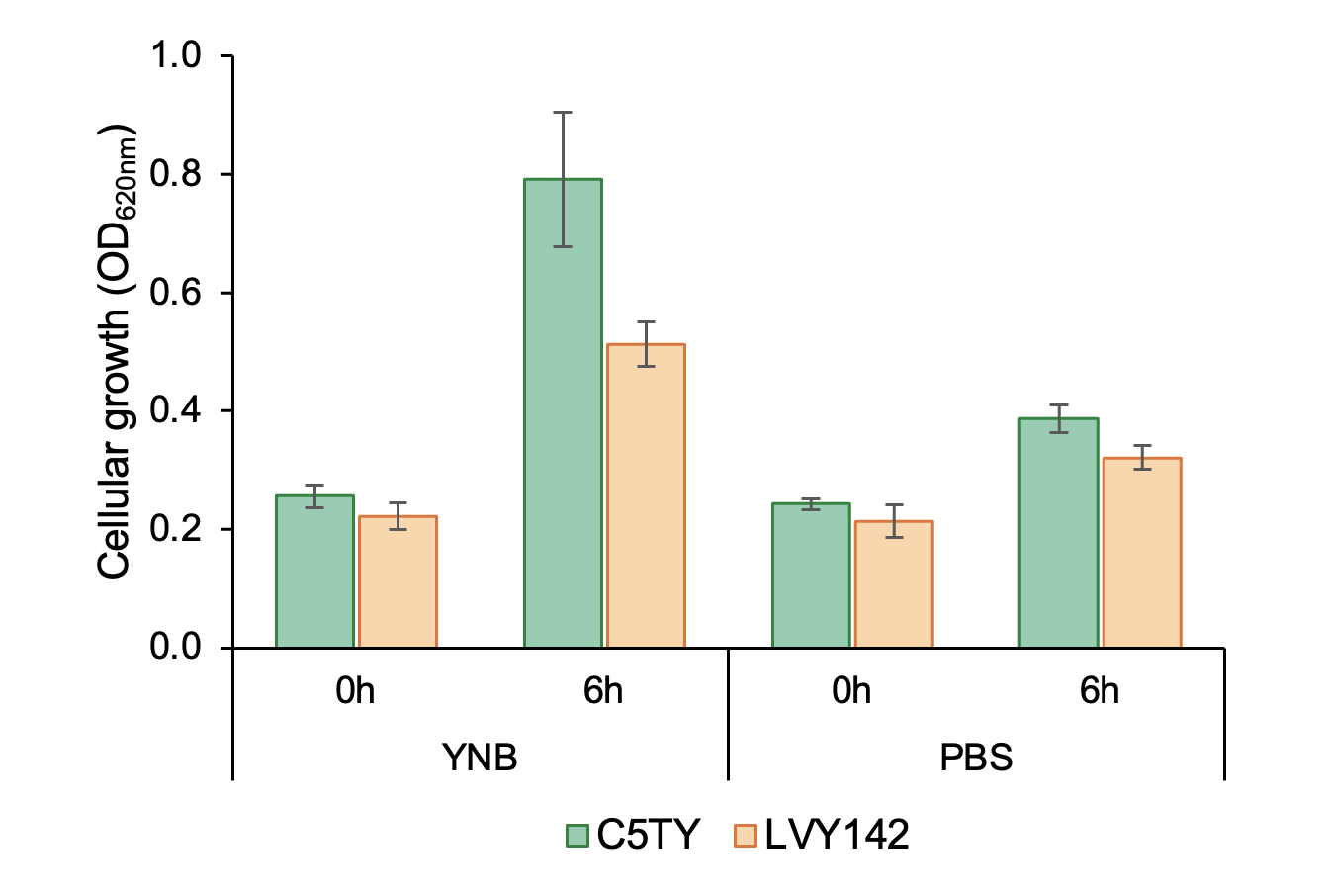

**Supplementary Figure S6. Growth of C5TY and LVY142 under biosensor assay conditions in YNB-KHP medium and PBS.** Cell growth (OD620) was measured at 0 and 6 h during incubation in microtiter plates containing 40 g/L glucose in YNB-KHP medium or phosphate-buffered saline (PBS). Values represent the means of two independent biological replicates, and error bars indicate standard deviations.

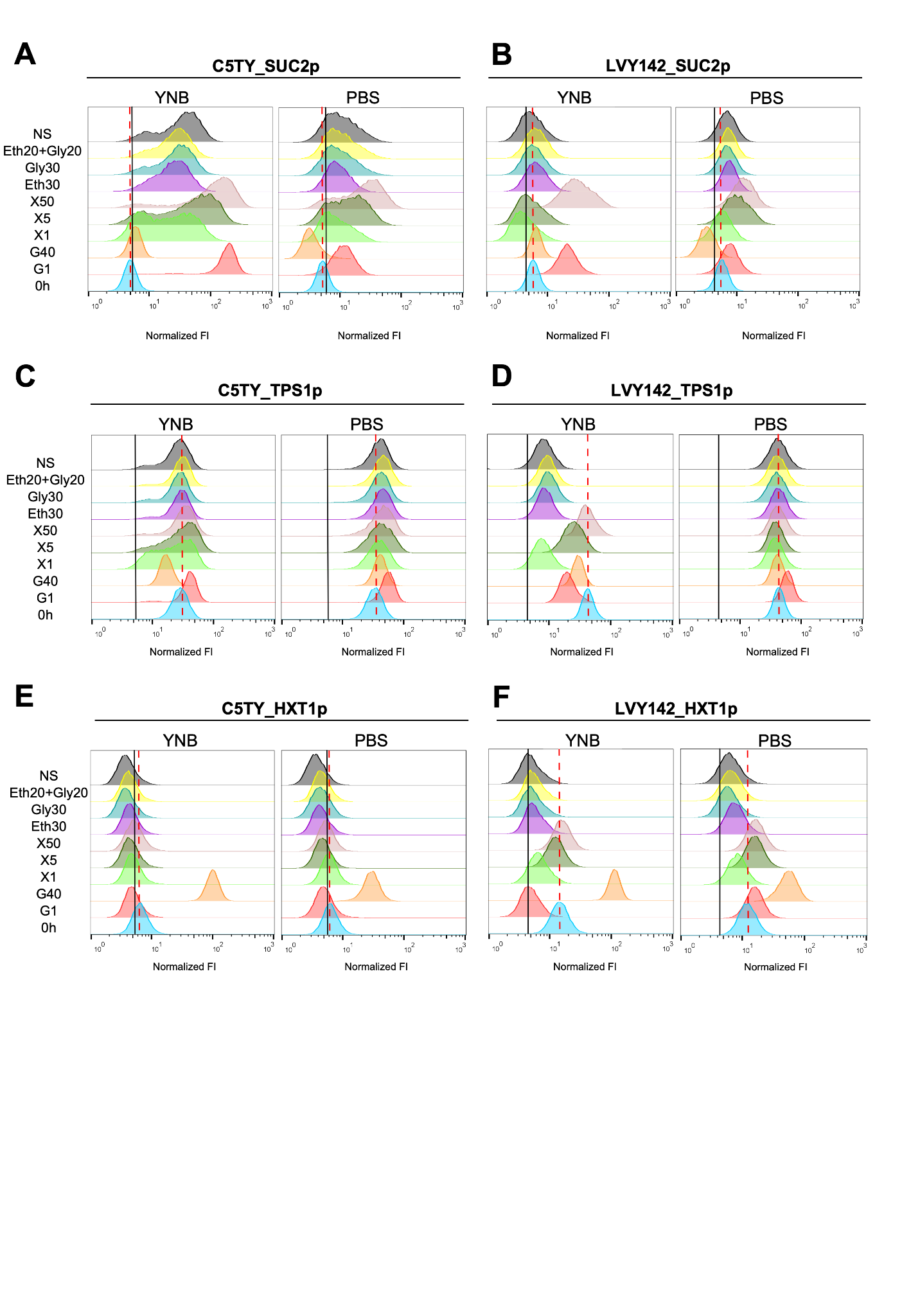
**Supplementary** **Figure S7. Biosensors’ profile of C5TY and LVY142 in different carbon sources in YNB-KHP and PBS.** Distribution of the Fluorescence Intensity (FI) normalized by cell size of the C5TY (A, C, D) and LVY142 (B, D, E) strains with *SUC2p* (A-B), *TPS1p* (C-D) or *HXT1p* (E-F) biosensors after 6h. The solid black line represents the average geometric mean of the autofluorescence given by the strains with the empty plasmid. The red dotted line marks the FI geometric mean after the repression culture (0h) for each biosensor and strain. Cultivations were performed in independent biological duplicates and the histograms show the concatenated data of both replicates. NS: No Sugar; Eth20+Gly20: 20 g/L ethanol and 20 g/L glycerol; Gly30: 30 g/L glycerol; Eth30: 30 g/L ethanol; X50: 50 g/L xylose; X5: 5 g/L xylose; X1: 1 g/L xylose; G40: 40 g/L glucose; G1: 1 g/L glucose.

**Supplementary tables**

**Supplementary Table 1.** Strains used for biosensor integration

| **Strain** | **Parental/Relevant genotype** | **Reference** |
| --- | --- | --- |
| C5TY (LVY59) | **PE-2***; MATα; CEN5::pTDH1-xylA-tTDH1; gre3Δ; ura3∆; CEN2::pADH1-XKS1-tADH1; CEN8::pADH1-XKS1-tADH1; CEN12::pTDH1-TAL1-tTDH1-pPGK1-RKI1-tPGK1; CEN13::pTDH1-TKL1-tTDH1-pPGK1-RPE1-tPGK1* | Santos et al., 2016 |
| LVY142 | **PE-2**; *MATα; CEN5::pPGK1-XYL1.2-tPGK1, pTDH1-XYL2-tTDH1; CEN2::pADH1-XKS1-tADH1; CEN3::pTDH1-XYL2-tTDH1; gre3Δ; CEN8::pADH1-XKS1-tADH1* | Santos et al., 2025 |
| *cln3∆* | **C5TY**; *cln3∆::hphMX4* | Santos et al., 2026 |
| *zwf1∆* | **C5TY**; *zwf1Δ::hphMX4* | Santos et al., 2026 |
| *yfh1∆* | **C5TY**; *yfh1Δ::hphMX4* | Manuscript in preparation |
| *yfh1^Y119S^* | ***yfh1Δ****; hphMX4∆::yfh1-Tyr119Ser* | Manuscript in preparation |
| *ypr1^V166D^* | ***ypr1Δ****; hphMX4∆::ypr1-Val166Asp* | Manuscript in preparation |

**Supplementary Table 2.** Normalized FI of control and mutants in different sugar conditions

| **C5TY** | | | | | | | | | | | | |
| --- | --- | --- | --- | --- | --- | --- | --- | --- | --- | --- | --- | --- |
|  | *HXT1p* | | | *SUC2p* | | | *TPS1p* | | | *YIpGFP* | | |
| 0h | 6.57 | ± | 0.16 | 5.03 | ± | 0.17 | 30.60 | ± | 4.10 | 7.03 | ± | 0.08 |
| G1 | 4.74 | ± | 0.21 | 152.00 | ± | 2.83 | 34.85 | ± | 2.05 | 6.37 | ± | 0.04 |
| G40 | 97.35 | ± | 0.64 | 6.07 | ± | 0.35 | 16.55 | ± | 0.07 | 6.78 | ± | 0.52 |
| X1 | 5.00 | ± | 0.00 | 16.85 | ± | 2.19 | 21.65 | ± | 1.91 | 5.51 | ± | 0.09 |
| X5 | 4.43 | ± | 0.13 | 37.00 | ± | 1.98 | 27.90 | ± | 0.57 | 5.13 | ± | 0.08 |
| X50 | 5.19 | ± | 0.09 | 85.45 | ± | 2.05 | 28.85 | ± | 0.64 | 5.83 | ± | 0.30 |
| Eth2%Gly2% | 4.26 | ± | 0.10 | 24.05 | ± | 0.49 | 27.40 | ± | 0.71 | 4.99 | ± | 0.23 |
| Eth3% | 4.83 | ± | 0.54 | 21.25 | ± | 1.63 | 26.55 | ± | 0.92 | 5.83 | ± | 0.81 |
| Gly3% | 4.40 | ± | 0.67 | 23.85 | ± | 1.63 | 23.95 | ± | 0.07 | 5.14 | ± | 0.93 |
| No sugar | 3.86 | ± | 0.06 | 24.20 | ± | 6.79 | 21.90 | ± | 1.27 | 4.92 | ± | 0.57 |
| ***cln3∆*** | | | | | | | | | | | | |
|  | *HXT1p* | | | *SUC2p* | | | *TPS1p* | | | *YIpGFP* | | |
| 0h | 4.525 | ± | 0.40 | 6.66 | ± | 0.10 | 35.95 | ± | 5.30 | 6.58 | ± | 0.11 |
| G1 | 4.04 | ± | 0.03 | 140.50 | ± | 6.36 | 41.45 | ± | 0.64 | 6.65 | ± | 0.18 |
| G40 | 59.00 | ± | 3.39 | 6.52 | ± | 0.05 | 19.30 | ± | 0.71 | 7.88 | ± | 0.28 |
| Eth2%Gly2% | 3.36 | ± | 0.06 | 30.70 | ± | 2.97 | 32.20 | ± | 2.55 | 5.13 | ± | 0.16 |
| Eth3% | 3.63 | ± | 0.28 | 25.85 | ± | 1.34 | 33.60 | ± | 3.82 | 5.62 | ± | 0.42 |
| Gly3% | 2.97 | ± | 0.18 | 24.50 | ± | 1.13 | 29.15 | ± | 2.62 | 4.92 | ± | 0.58 |
| X1 | 4.38 | ± | 0.23 | 24.35 | ± | 4.88 | 35.50 | ± | 2.26 | 6.17 | ± | 0.49 |
| X5 | 3.905 | ± | 0.08 | 58.00 | ± | 8.63 | 35.50 | ± | 1.70 | 5.80 | ± | 0.22 |
| X50 | 4.245 | ± | 0.02 | 102.60 | ± | 28.85 | 33.70 | ± | 1.13 | 6.72 | ± | 0.07 |
| No sugar | 2.89 | ± | 0.01 | 29.20 | ± | 10.89 | 27.50 | ± | 3.11 | 5.03 | ± | 0.21 |
| ***yfh1^Y119S^*** | | | | | | | | | | | | |
|  | *HXT1p* | | | *SUC2p* | | | *TPS1p* | | | *YIpGFP* | | |
| 0h | 7.92 | ± | 0.04 | 7.40 | ± | 0.18 | 31.20 | ± | 1.13 | 6.50 | ± | 0.13 |
| G1 | 6.20 | ± | 0.18 | 100.05 | ± | 19.73 | 48.25 | ± | 2.05 | 7.54 | ± | 0.72 |
| G40 | 112.00 | ± | 8.49 | 7.73 | ± | 0.13 | 20.95 | ± | 0.78 | 10.05 | ± | 0.35 |
| X1 | 6.39 | ± | 0.33 | 19.50 | ± | 9.19 | 23.95 | ± | 5.44 | 6.88 | ± | 0.99 |
| X5 | 6.18 | ± | 0.22 | 35.65 | ± | 2.76 | 29.80 | ± | 0.85 | 8.54 | ± | 0.83 |
| X50 | 6.96 | ± | 0.13 | 50.00 | ± | 13.72 | 31.40 | ± | 2.26 | 7.02 | ± | 0.87 |
| Eth2%Gly2% | 6.67 | ± | 0.20 | 8.40 | ± | 0.88 | 18.20 | ± | 0.28 | 6.59 | ± | 0.17 |
| Eth3% | 6.82 | ± | 0.06 | 7.01 | ± | 0.25 | 14.90 | ± | 0.42 | 6.86 | ± | 0.30 |
| Gly3% | 6.42 | ± | 0.23 | 9.35 | ± | 0.93 | 18.25 | ± | 0.07 | 6.23 | ± | 0.07 |
| No sugar | 6.03 | ± | 0.25 | 8.88 | ± | 0.57 | 14.25 | ± | 0.78 | 6.25 | ± | 0.23 |
| ***yfh1∆*** | | | | | | | | | | | | |
|  | *HXT1p* | | | *SUC2p* | | | *TPS1p* | | | *YIpGFP* | | |
| 0h | 16.70 | ± | 2.26 | 19.40 | ± | 5.80 | 42.85 | ± | 1.20 | 7.89 | ± | 0.57 |
| G1 | 10.80 | ± | 0.85 | 35.05 | ± | 0.64 | 59.30 | ± | 5.52 | 7.76 | ± | 0.48 |
| G40 | 57.35 | ± | 4.74 | 15.50 | ± | 2.40 | 35.40 | ± | 2.40 | 8.12 | ± | 0.54 |
| X1 | 12.10 | ± | 2.12 | 20.45 | ± | 1.91 | 36.80 | ± | 7.64 | 6.45 | ± | 0.33 |
| X5 | 12.60 | ± | 1.56 | 25.70 | ± | 4.10 | 38.80 | ± | 7.50 | 6.66 | ± | 0.55 |
| X50 | 14.10 | ± | 2.26 | 33.05 | ± | 8.84 | 42.05 | ± | 7.57 | 7.40 | ± | 0.16 |
| Eth2%Gly2% | 13.10 | ± | 2.12 | 17.70 | ± | 4.10 | 34.65 | ± | 9.83 | 6.75 | ± | 0.40 |
| Eth3% | 12.55 | ± | 2.05 | 16.95 | ± | 3.89 | 32.25 | ± | 10.54 | 6.71 | ± | 0.02 |
| Gly3% | 12.10 | ± | 1.98 | 20.25 | ± | 3.75 | 36.30 | ± | 7.07 | 6.47 | ± | 0.42 |
| No sugar | 11.95 | ± | 0.49 | 17.65 | ± | 0.07 | 31.40 | ± | 3.82 | 6.51 | ± | 1.03 |
| ***ypr1^V166D^*** | | | | | | | | | | | | |
|  | *HXT1p* | | | *SUC2p* | | | *TPS1p* | | | *YIpGFP* | | |
| 0h | 5.91 | ± | 0.34 | 5.01 | ± | 0.05 | 36.60 | ± | 5.37 | 5.00 | ± | 0.40 |
| G1 | 4.56 | ± | 0.14 | 147.50 | ± | 19.09 | 37.40 | ± | 2.12 | 6.25 | ± | 0.28 |
| G40 | 97.50 | ± | 2.12 | 5.90 | ± | 0.52 | 17.30 | ± | 1.27 | 6.71 | ± | 0.48 |
| X1 | 4.01 | ± | 0.34 | 36.80 | ± | 30.83 | 33.25 | ± | 0.64 | 5.49 | ± | 0.56 |
| X5 | 4.52 | ± | 0.55 | 55.45 | ± | 8.27 | 34.65 | ± | 4.17 | 6.43 | ± | 0.34 |
| X50 | 5.12 | ± | 0.20 | 89.50 | ± | 8.91 | 34.90 | ± | 3.54 | 6.85 | ± | 0.23 |
| Eth2%Gly2% | 4.06 | ± | 0.04 | 20.80 | ± | 2.26 | 31.75 | ± | 4.17 | 4.99 | ± | 0.11 |
| Eth3% | 4.20 | ± | 0.76 | 16.50 | ± | 0.57 | 29.75 | ± | 0.21 | 5.29 | ± | 0.52 |
| Gly3% | 4.29 | ± | 0.12 | 15.45 | ± | 1.20 | 27.65 | ± | 8.84 | 5.37 | ± | 0.49 |
| No sugar | 4.36 | ± | 0.93 | 8.88 | ± | 1.58 | 13.50 | ± | 1.27 | 5.21 | ± | 0.63 |
| **C5TY (media supplemented with methionine)** | | | | | | | | | | | | |
|  | *HXT1p* | | | *SUC2p* | | | *TPS1p* | | | *YIpGFP* | | |
| 0h | 6.77 | ± | 0.67 | 4.86 | ± | 0.31 | 36.75 | ± | 1.91 | 6.32 | ± | 0.42 |
| G1 | 4.20 | ± | 0.43 | 155.00 | ± | 11.31 | 36.80 | ± | 3.54 | 5.12 | ± | 0.53 |
| G40 | 115.50 | ± | 7.78 | 5.29 | ± | 0.40 | 18.80 | ± | 1.41 | 7.51 | ± | 0.78 |
| X1 | 4.40 | ± | 0.30 | 36.55 | ± | 20.01 | 30.70 | ± | 2.83 | 4.42 | ± | 0.06 |
| X5 | 4.25 | ± | 0.11 | 81.10 | ± | 46.53 | 35.15 | ± | 1.77 | 4.57 | ± | 0.35 |
| X50 | 5.64 | ± | 0.18 | 124.50 | ± | 27.58 | 34.85 | ± | 2.62 | 5.83 | ± | 0.13 |
| Eth2%Gly2% | 4.48 | ± | 0.42 | 15.60 | ± | 0.85 | 26.50 | ± | 1.70 | 4.80 | ± | 0.28 |
| Eth3% | 5.29 | ± | 0.45 | 14.80 | ± | 0.99 | 26.15 | ± | 3.18 | 5.64 | ± | 0.06 |
| Gly3% | 4.24 | ± | 0.39 | 21.95 | ± | 2.47 | 22.35 | ± | 5.02 | 4.30 | ± | 0.17 |
| No sugar | 4.10 | ± | 0.50 | 22.33 | ± | 21.31 | 17.95 | ± | 7.99 | 4.28 | ± | 0.04 |
| ***zwf1∆* (media supplemented with methionine)** | | | | | | | | | | | | |
|  | *HXT1p* | | | *SUC2p* | | | *TPS1p* | | | *YIpGFP* | | |
| 0h | 17.15 | ± | 1.91 | 5.14 | ± | 0.72 | 34.75 | ± | 4.88 | 8.01 | ± | 0.27 |
| G1 | 9.59 | ± | 0.59 | 166.50 | ± | 10.61 | 47.70 | ± | 4.53 | 7.13 | ± | 0.37 |
| G40 | 118.00 | ± | 1.41 | 4.63 | ± | 0.18 | 26.95 | ± | 3.89 | 7.60 | ± | 0.42 |
| X1 | 11.98 | ± | 2.86 | 68.75 | ± | 2.05 | 44.55 | ± | 2.05 | 6.25 | ± | 0.18 |
| X5 | 9.93 | ± | 2.08 | 101.50 | ± | 16.26 | 44.25 | ± | 2.76 | 6.27 | ± | 0.156 |
| X50 | 11.80 | ± | 1.27 | 147.00 | ± | 7.07 | 43.50 | ± | 2.83 | 7.15 | ± | 0.01 |
| Eth2%Gly2% | 12.70 | ± | 1.13 | 19.40 | ± | 2.83 | 37.90 | ± | 1.27 | 7.12 | ± | 0.11 |
| Eth3% | 13.40 | ± | 1.84 | 16.15 | ± | 0.92 | 39.90 | ± | 0.28 | 7.19 | ± | 0.83 |
| Gly3% | 10.70 | ± | 0.00 | 44.75 | ± | 4.60 | 36.45 | ± | 3.46 | 5.81 | ± | 0.38 |
| No sugar | 11.44 | ± | 2.21 | 38.90 | ± | 20.79 | 35.20 | ± | 1.13 | 5.73 | ± | 0.30 |

0h – After the repression condition; G1 – 1 g/L glucose; G40 – 40 g/L glucose; X1 – 1 g/L xylose; X5 – 5 g/L xylose; X50 – 50 g/L xylose; Eth2%Gly2% – 20 g/L ethanol and 20 g/L glycerol; Eth3% – 30 g/L ethanol; Gly3% – 30 g/L glycerol.
